# PyraMeth: A Lightweight Framework for Low-Coverage Nanopore 5mC Methylation Quantification

**DOI:** 10.64898/2026.12.27.777027

**Authors:** Yifu Xiao, Tao Sheng, Zeyu Zhong, Yichen Zhu, Qingcan Gao, Shaokai Wang, Peng Ni, Jianxin Wang

## Abstract

Site-level DNA methylation frequencies underpin tumor profiling and regulatory analyses, but low-coverage nanopore datasets often contain only a few reads per CpG. Existing callers primarily optimize read-level classification and recover site-level frequencies by averaging, an approach that becomes unstable at low coverage. We introduce PyraMeth, a lightweight two-stage read-to-site framework that couples a compact hierarchical temporal encoder with a distribution-to-frequency estimator using read-probability distributions and neighboring-CpG context. Trained on HG002, PyraMeth consistently improved agreement with WGBS or EM-seq references across HG001–HG004 at 5 kHz and HG002–HG004 at 4 kHz, with the clearest gains at low coverage. Without retraining, PyraMeth preserved RRBS-supported tumor–normal methylation effects in COLO829/COLO829BL, quantified reduced-purity in silico tumor mixtures, and generalized to an independent 2.9*×* MinION run. Its compact encoder also enabled offline inference on consumer laptop GPUs. By treating low-coverage methylation quantification as explicit read-to-site inference, PyraMeth provides accurate and portable site-level estimates for downstream epigenomic analysis.

## 1 INTRODUCTION

DNA methylation at the 5-position of cytosine (5mC) is a central epigenetic mark in gene regulation, transposon silencing, genomic imprinting, and mammalian development[1–3]. Its variation across cell types and genomic contexts[4], ageing and disease[5, 6], and environmental exposures[7, 8] motivates methylation-based cancer-risk biomarker discovery[9] and molecular classification of central nervous system, pediatric brain, and acute leukemia tumors[10–12]. Methylation classification can also inform intraoperative neurosurgical strategy[13]. These applications depend on the methylation frequency at each CpG, not only on whether an individual DNA molecule is classified as methylated. The distinction is especially important for sparse epigenomic tumor classification[14, 15], where intermediate frequencies can reflect cellular admixture, and for accessible specimens whose methylation profiles remain tissue dependent[16]. Quantitative profiles also support cohort comparison and allele-specific analysis.

Whole-genome bisulfite sequencing (WGBS) remains a reference assay for CpG methylation, but amplification bias[17, 18], incomplete conversion[19], uneven recovery of GC-rich regions[20], and lengthy sample preparation complicate rapid or large-scale use. Oxford Nanopore Technologies (ONT) sequencing instead detects modified bases directly from native ionic current[21, 22]. R10.4.1 chemistry improves signal fidelity and homopolymer resolution[23], adaptive sampling permits real-time enrichment[24], and MinION devices can move sequencing closer to the point of sample collection. Studies with limited sequencing time, DNA input, or budget may not reach high coverage. This coverage limit, rather than device class alone, motivates a site estimator that remains stable when only a few reads cover each CpG. We evaluate computational requirements separately.

Nanopore 5mC callers have progressed from event-level hidden Markov models in Nanopolish[25] to neural encoders such as DeepMod[26], DeepSignal[27], DeepMod2[28], Dorado/Remora, and the 34.8-million-parameter Rockfish Transformer[29]. Sequence-language models have also predicted methylation across sequence contexts and species[30], although that task is distinct from direct 5mC quantification using ONT ionic current. These methods principally optimize read-level methylation evidence. The downstream quantity, site-level methylation frequency, is usually obtained afterwards by averaging read probabilities or binary calls. With only a few covering reads, that average can take only a small set of values, has high sampling variance, and propagates systematic read-level error. Accurate read classification is therefore necessary but not sufficient for quantitative methylation profiling at low coverage.

The read-level and site-level stages have different modeling requirements. Ionic current carries 5mC evidence over fine base-dwell fluctuations, k-mer-dependent current profiles shaped by the nanopore sensing region[22], and correlated patterns across k-mers containing the target CpG[31]; a compact encoder should integrate these scales without a large Transformer backbone. Site inference, in turn, should use the full read-probability distribution at low coverage and local CpG context rather than assume that their mean is an unbiased frequency estimate.

We therefore developed PyraMeth as a two-phase read-to-site framework. A compact Hierarchical Temporal Encoder (HTE) generates multi-scale read-level evidence, and a site-level estimator maps the resulting probability distribution and neighboring-CpG context directly to methylation frequency. Model-based site estimation was introduced for PacBio CCS reads in our earlier ccsmeth method[32]; PyraMeth adapts this principle to noisy R10.4.1 ionic-current evidence at low coverage and makes site inference an integral modeling stage rather than a smoothing add-on. The histogram–BiGRU aggregation design follows that lineage, whereas the compact raw-current HTE and its coupling, training, and validation for R10.4.1 ONT data are introduced here. We first test whether this design improves site-level agreement with matched WGBS or EM-seq across GIAB samples. We then apply the HG002-trained model without retraining to COLO829 and COLO829BL to test whether it quantifies RRBS-anchored tumor–normal effects as tumor purity is reduced. A same-encoder ablation examines whether learned site inference explains the depth-dependent gain. Independent MinION data and laptop benchmarks assess generalization and computational requirements, whereas mouse, functional-region, and haplotype analyses assess performance in additional biological settings.

## 2 RESULTS

### 2.1 PyraMeth combines read-level classification and site-level methylation estimation

The resulting two-phase read-to-site workflow is shown in Figure 1. In phase 1, a compact Hierarchical Temporal Encoder (HTE) converts a CpG-centered signal window into a read-level methylation probability. The encoder combines scalar current values with nucleotide context, processes the signal through progressively downsampled temporal-attention blocks, and preserves cross-scale information in channel-specific *[CLS]* tokens. This design lets the read-level model capture both local current deflections and broader k-mer-context patterns without using a large transformer backbone (Methods).

**FIGURE 1.**
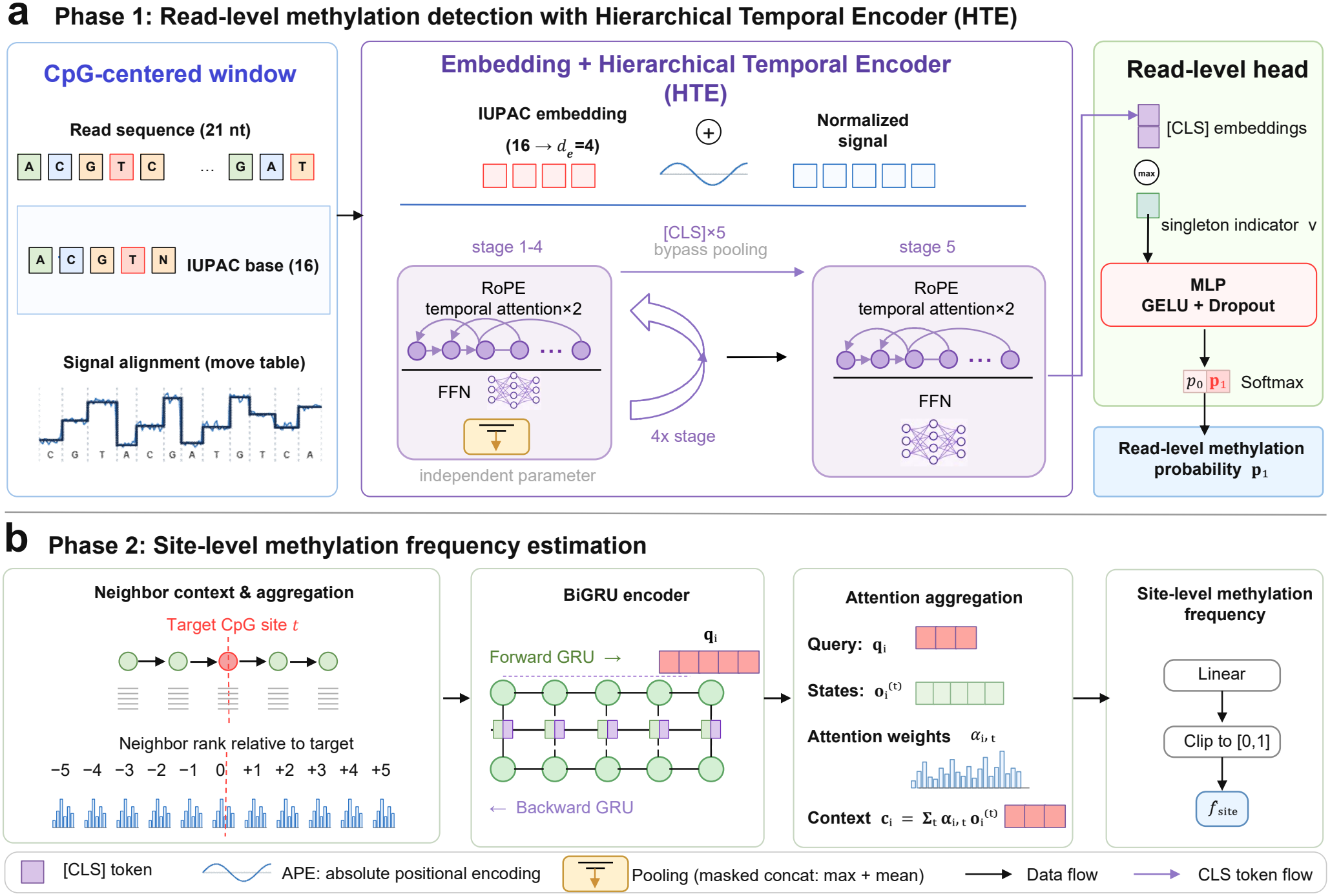
Architecture of PyraMeth. **a** The Hierarchical Temporal Encoder (HTE) processes a 5-channel × 315-sample signal window through five Token Mixing blocks interleaved with four masked concatenation pooling stages, producing a *[CLS]*-based read-level methylation probability. **b** The site-level estimation module summarizes the read-level probabilities at each CpG site as a histogram and applies an attention-weighted BiGRU over the target site and its neighboring CpGs (with their genomic offsets) to estimate the site-level methylation frequency directly.

In phase 2, PyraMeth maps read-level evidence to site-level methylation frequency directly. For each CpG, the read-level probabilities are summarized as a probability histogram and analyzed together with neighboring CpGs by an attention-weighted BiGRU estimator. This phase learns a distribution-to-frequency mapping, rather than assuming that the mean of a small number of read-level calls is an unbiased site-level estimate. We therefore tested whether explicit read-to-site modeling improves site-level methylation frequency estimates at low coverage, where post-processing averages of read-level calls are least reliable.

### 2.2 PyraMeth improves site-level methylation estimates at low coverage

Across the GIAB benchmarks, PyraMeth gives the strongest site-level agreement with matched WGBS/EM-seq ground truth, with the largest differences from existing callers observed at low coverage.

We first inspected the 5× regime, where only a few nanopore reads cover each CpG and read-level errors are hardest to average out. With every caller scored on the same subsampled reads and the same common CpG sites, baseline predictions formed discrete frequency bands because post-processing averaging can return only the fractions allowed by the local read count. PyraMeth instead produced a continuous, diagonal-aligned distribution across the full ground-truth methylation range, consistent with learning a distribution-to-frequency mapping rather than averaging read calls (Figure 2a; the same comparison across increasing sequencing depth is shown in Supplementary Figure S1).

**FIGURE 2.**
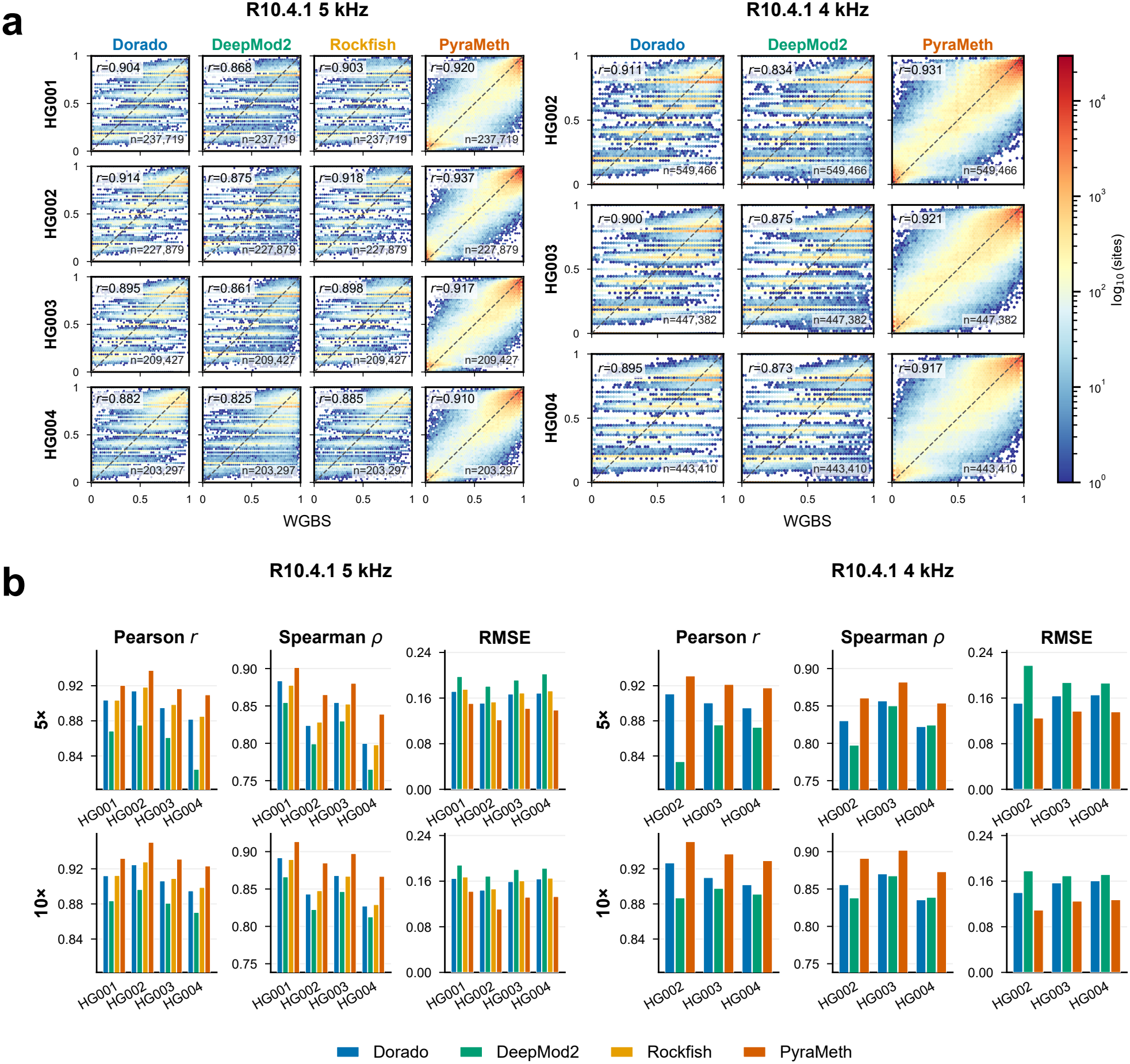
Per-site frequency calibration and low-coverage site-level metrics in GIAB samples. **a** Per-site 5mC methylation frequency at 5× coverage on chromosome 1. R10.4.1 5 kHz includes HG001–HG004 and four callers; R10.4.1 4 kHz includes HG002–HG004 and three callers because no Rockfish model is released for 4 kHz. Within each sample, all callers use the same subsampled reads and common CpG sites covered at ≥ 5× by the matched WGBS/EM-seq ground truth and every caller shown. Each cell plots nanopore-estimated frequency against the matched ground truth; color indicates log_10_ site density, the dashed line marks *y* = *x*, and Pearson *r* is computed on the displayed common sites. **b** Grouped bars compare Pearson *r*, Spearman *ρ*, and RMSE at 5× and 10× coverage. The *r* and *ρ* panels use shared zoomed *y*-axes; RMSE is zero-based. Complete per-depth values, including full depth, are in Tables S1–S7.

The low-coverage metrics show the same pattern quantitatively (Figure 2b). At 5× on the 5 kHz GIAB benchmark, where all four callers could be compared across HG001–HG004, PyraMeth leads the best comparator in every sample by 0.017–0.025 in Pearson *r* and lowers RMSE by 12–19% (for example, 0.122 versus 0.151 on HG002). Its Pearson correlation spans 0.910– 0.937, compared with 0.885–0.918 for the strongest Rockfish or Dorado result and 0.825–0.875 for DeepMod2. At 10×, PyraMeth reaches *r* = 0.923–0.950 and maintains a 0.020–0.024 lead over Rockfish across all four samples.

The depth curves then show how this advantage changes as read support accumulates (Figure 3a). At full sequencing depth (59.5–84.4× depending on sample), PyraMeth achieves *r* = 0.949, 0.970, 0.954, and 0.942 for HG001–HG004. The advantage over comparators is smaller than at 5×–10×, as expected when read averaging begins to saturate, but PyraMeth still has the lowest RMSE on HG002–HG004 and trails the best caller by at most 0.003 in Pearson *r* on HG001. Complete per-depth values for all subsampled depths are reported per sample in Tables S1–S4. The results across four samples suggest that the low-coverage gain is not specific to HG002, the training sample.

**FIGURE 3.**
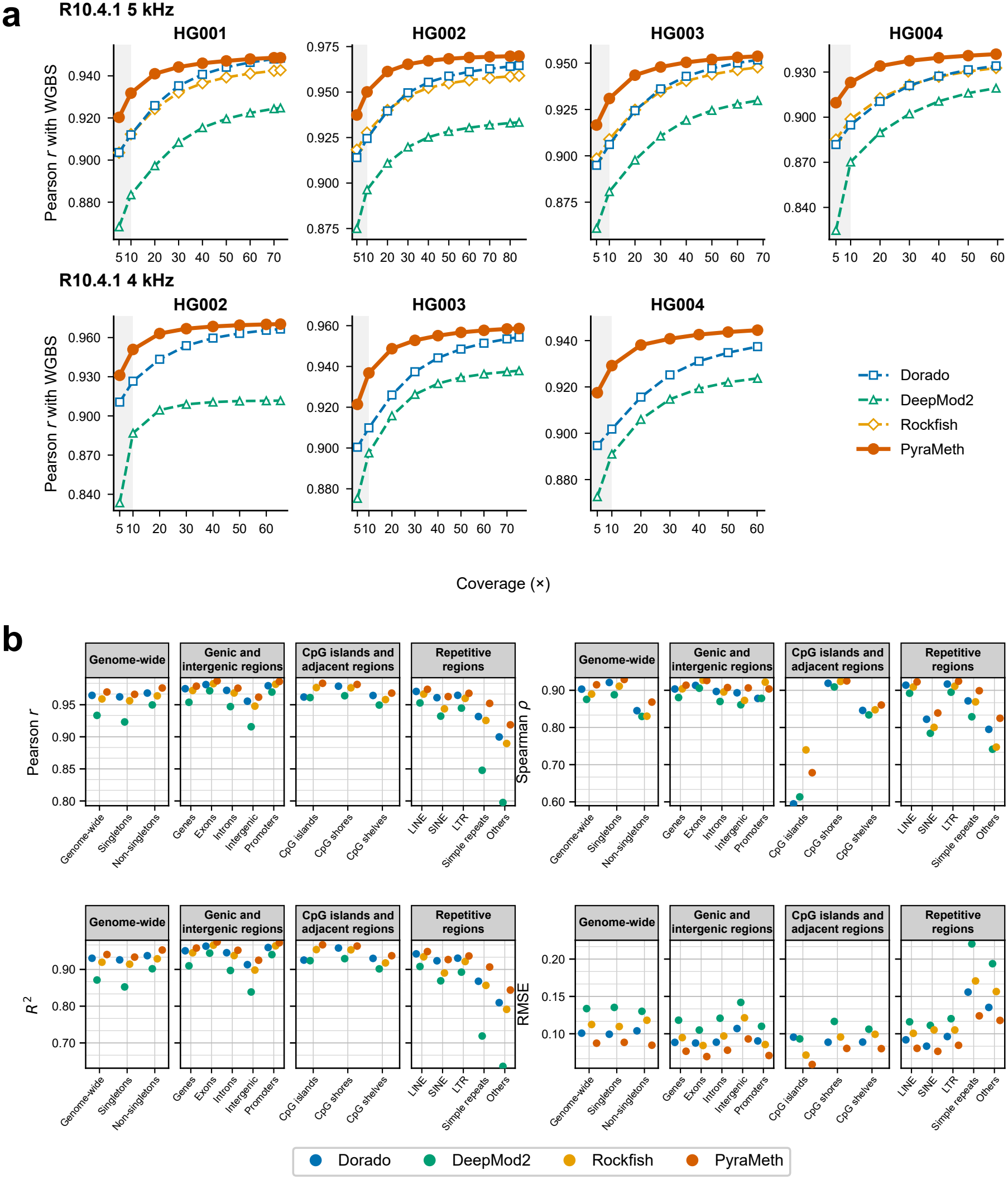
Coverage-dependent and region-stratified site-level 5mC methylation frequency estimation. **a** Pearson correlation with matched WGBS/EM-seq ground truth across sequencing depths for PyraMeth and baseline methods. Curves are means over five subsampling replicates, with replicate values in Tables S1–S7. Gray shading marks the low-coverage range (≤10×). R10.4.1 5 kHz is shown for HG001–HG004 with four callers; R10.4.1 4 kHz is shown for HG002–HG004 with three callers because HG001 and Rockfish are unavailable for this chemistry. **b** Site-level metrics across genomic regions for HG002 (R10.4.1 5 kHz, chromosome 1, full depth 84.4×). Pearson *r*, Spearman *ρ, R*^2^, and RMSE are shown for PyraMeth and three comparator methods across sixteen genomic contexts. Regions are grouped by CpG multiplicity, gene annotation, CpG density context, and repeat class; points are horizontally jittered for clarity.

We evaluated whether the same coverage-dependent pattern was reproduced in R10.4.1 4 kHz data, using a dedicated model trained with the same two-phase pipeline. Rockfish provides no publicly available 4 kHz model; comparisons are therefore restricted to Dorado and DeepMod2 (Figure 3a and Figure 2b; complete per-depth values per sample in Tables S5–S7).

The same depth interaction is reproduced at 4 kHz: PyraMeth leads both available comparators at every tested depth, with its largest margins at 5×. At that depth, it reaches *r* = 0.918– 0.931, exceeds Dorado by 0.020–0.023, and lowers RMSE by 16–18%; at 10×, it reaches *r* = 0.929–0.951. The lead persists but narrows at full depth (60.1×–75.2×), where *r* = 0.945– 0.970. These data show that the two-phase procedure can be reproduced for 4 kHz data with a dedicated model; they do not constitute zero-shot transfer between pore speeds.

We also localized the site-level advantage across genomic contexts. At full depth on HG002 chromosome 1, PyraMeth has the highest Pearson *r* in all sixteen evaluated categories, with the same overall ordering for Spearman *ρ, r*^2^, and RMSE (Figure 3b). Its margin over Rockfish is widest in heterogeneous simple and unclassified repeats, SINEs, and intergenic regions, but narrows in the more strongly bimodal exon, CpG-shore, and CpG-island contexts. The estimator-only regional comparison below tests whether this contrast arises from learned site inference rather than from read-level discrimination alone (Figure 5; complete values in Table S11).

### 2.3 Read-level performance of the compact encoder

The site estimator depends on reliable read-level probabilities from the compact encoder. On HG002 (R10.4.1 5 kHz), PyraMeth achieved read-level discrimination close to Rockfish while using 23-fold fewer parameters (Table S9). PyraMeth reached AUC 0.9964 and AUPR 0.9972, exceeding Dorado (AUC 0.9822) and DeepMod2 (AUC 0.9922), and trailing Rockfish by only 0.0015 in AUC and 0.0011 in AUPR. Among the compact callers, PyraMeth also had the lowest false-discovery rate (0.011 versus 0.028 for Dorado and 0.034 for DeepMod2). Its high discrimination was therefore not accompanied by excess methylation overcalling.

This read-level performance was stable across samples and pore speeds. Across the four 5 kHz GIAB samples, PyraMeth remained within 0.0015–0.0027 AUC of Rockfish while outperforming Dorado and DeepMod2 on every sample (Supplementary Figure S3a). Under the 4 kHz chemistry, for which no public Rockfish model is available, PyraMeth had the highest specificity and precision on every sample and the highest AUC and AUPR on HG002; on HG003 and HG004, DeepMod2 was marginally higher for AUC and AUPR, with absolute differences no larger than 0.0018 (Supplementary Figure S3b). Thus, the compact encoder maintained informative read-level evidence across sequencing conditions and was not limited to the HG002 5 kHz data.

Region-stratified evaluation showed the same pattern. Across sixteen genomic categories on HG002 chromosome 1, PyraMeth achieved AUC within 0.0024 of Rockfish and consistently exceeded Dorado and DeepMod2 (Supplementary Figure S2). The smallest PyraMeth–Rockfish gaps occurred at non-singleton CpG sites and in genic annotations, whereas isolated CpG sites and some CpG-island contexts showed larger gaps and higher FDR. The compact encoder therefore provides informative read-level probabilities for the subsequent site-level estimator.

### 2.4 Tumor–normal methylation analysis in COLO829 and in silico mixtures

Read-level performance alone does not establish that the complete two-stage model can estimate methylation frequencies in samples with different site-level states. We therefore applied the HG002-trained pipeline without retraining to the COLO829 cutaneous melanoma cell line and its patient-matched normal line COLO829BL (R10.4.1 5 kHz). The site-level estimator receives read-probability distributions, neighboring CpG evidence, and relative genomic distances, but no absolute genomic coordinate or site identity. The COLO829 evaluation therefore tests inference from the observed read evidence rather than recall of site-specific methylation values from the training genome.

Against matched RRBS ground truth (CpG sites with ≥ 5× coverage in both assays; Figure 4), PyraMeth achieved the highest Pearson correlation and the lowest RMSE of all four callers on COLO829 (*r* = 0.973, RMSE = 0.101; *n* = 4.74 × 10^5^ sites), ahead of Rockfish (*r* = 0.965, RMSE = 0.123), Dorado (*r* = 0.949, RMSE = 0.147), and DeepMod2 (*r* = 0.948, RMSE = 0.148). The same ranking held on COLO829BL, where all callers had lower agreement: PyraMeth led on Pearson and RMSE (*r* = 0.906, RMSE = 0.173) over Rockfish (*r* = 0.894, RMSE = 0.194), DeepMod2 (*r* = 0.879, RMSE = 0.205), and Dorado (*r* = 0.875, RMSE = 0.208). On Spearman *ρ*, the four callers were similar (tumor: 0.897 for PyraMeth versus 0.906 for Rockfish; normal: 0.862 versus 0.863). The larger improvement in Pearson correlation and RMSE is consistent with better estimation at intermediate methylation levels, whereas saturated near-0 and near-1 sites dominate the rank statistic (Figure 4a).

**FIGURE 4.**
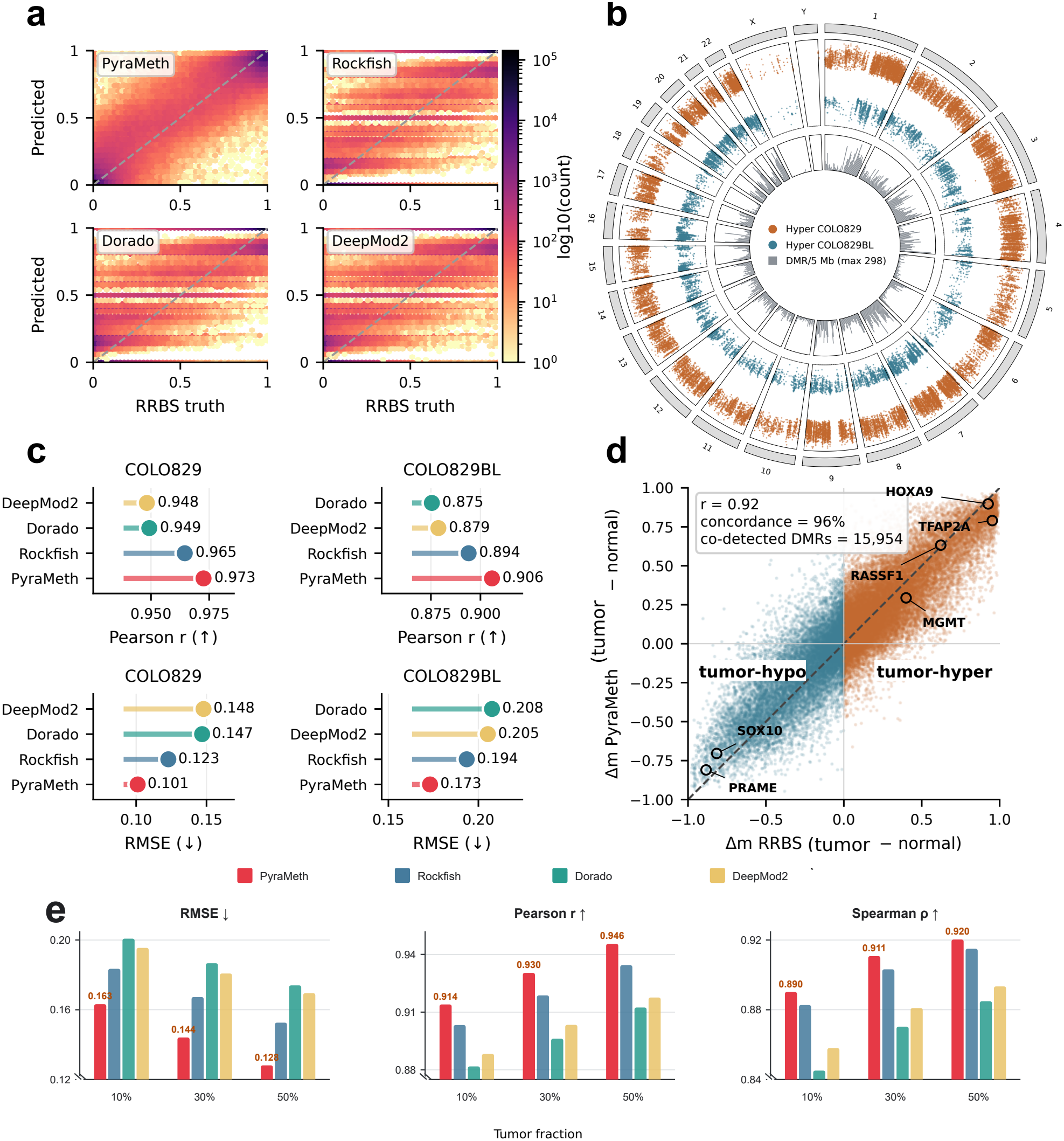
Tumor methylation profiling in COLO829 and matched normal COLO829BL (R10.4.1 5 kHz; RRBS truth; CpGs with ≥ 5× coverage in both assays). **a** Hexbin densities of predicted versus RRBS methylation frequencies for four callers; dashed line, *y* = *x*. **b** Circos view of PyraMeth tumor–normal DMRs (CHM13v2.0): chromosome ideogram (outer), per-DMR methylation difference (orange, COLO829 hypermethylation; teal, COLO829BL hypermethylation), and DMR density per 5 Mb (inner). **c** Pearson *r* and RMSE for both samples. **d** PyraMeth versus RRBS tumor–normal differences in independent 1 kb RRBS-covered windows without DMR selection (*r* = 0.92; 96% direction concordance across 20,600 windows with |Δ*m*| ≥ 0.2); selected cancer-associated promoters are labeled. **e** Accuracy for 10%, 30%, and 50% in silico mixtures at 5× depth against fraction-matched synthetic RRBS truth (one seeded subsample per fraction; truncated y-axes). Across this range, PyraMeth RMSE decreased from 0.163 to 0.128, Pearson *r* increased from 0.914 to 0.946, and Spearman *ρ* increased from 0.890 to 0.920.

To test reduced tumor purity, we mixed COLO829 and COLO829BL reads at 10%, 30%, and 50% tumor fractions at a nominal depth of 5× and compared each mixture with its fraction-matched synthetic RRBS truth (Figure 4e). Across this single-seed dilution series, PyraMeth had the highest Pearson and Spearman correlations and the lowest RMSE at every fraction; its RMSE was 11.1–16.1% lower than that of the strongest comparator, Rockfish. Agreement across the three fractions shows that the estimator remains responsive to mixture-dependent intermediate frequencies rather than assigning fixed methylation values to CpG sites. Because tumor fraction was specified by construction, this experiment evaluates methylation quantification under reduced tumor purity, not direct prediction of an unknown tumor fraction. Such quantification is a prerequisite for future purity estimation, tumor detection, and molecular subtyping in low-tumor-content samples, but those clinical tasks require separate validation.

Calling 5mC genome-wide from the full-depth PyraMeth frequencies and contrasting the two samples with DSS[33] identified differential methylation between tumor and matched normal: 46,874 differentially methylated regions (DMRs), comprising 34,047 regions hypermethylated and 12,827 regions hypomethylated in the tumor, distributed genome-wide (Figure 4b). At single-read resolution, the *HOXA* developmental gene cluster on chromosome 7 illustrates this contrast directly: PyraMeth calls were densely methylated across the cluster in the tumor but predominantly unmethylated in the matched normal, and the PyraMeth-derived DMRs coincided with the CpG-island promoters of the *HOXA* genes (Supplementary Figure S4).

To compare these regional changes with an independent short-read assay without selecting windows from the PyraMeth DMR calls, we compared the tumor−normal methylation difference (Δ*m*) measured by PyraMeth and RRBS across fixed 1 kb windows defined on RRBS-covered CpGs (Figure 4d). Effect sizes were strongly correlated (*r* = 0.92) and 96% direction-concordant across the 20,600 RRBS-differential windows, of which 15,954 were also detected as differential by PyraMeth. The agreement spanned both directions, including promoter hypermethylation at *RASSF1, HOXA9, MGMT*, and *TFAP2A*, and hypomethylation at *SOX10* and *PRAME*. A further 92% of the 46,874 PyraMeth DMRs lay outside the regions covered by these RRBS data but were covered by genome-wide ONT sequencing (Supplementary Figure S5). Within 394 RRBS DMRs supported by 48,859 CpG dyads jointly covered at ≥ 5× by RRBS and all four callers, PyraMeth produced the highest regional tumor–normal effect-size correlation (*r* = 0.964, versus 0.956–0.960) and the lowest MAE (0.120, versus 0.126–0.132), although the absolute between-caller differences were modest (Supplementary Figure S6). In a separate end-to-end analysis using 47,928 windows defined independently by RRBS, PyraMeth achieved the highest regional correlation (*r* = 0.905), the lowest MAE (0.079), and the highest end-to-end F1 (0.792; 0.741–0.787 for the other callers; Supplementary Figure S7). Systematic benchmarking on primary tumor tissue will nonetheless be needed before drawing conclusions about clinical performance.

### 2.5 Site-level estimation improves accuracy at low coverage

We then asked whether learned site inference—rather than read accuracy alone—accounts for the low-coverage advantage. Table 1 isolates this effect by comparing the full PyraMeth pipeline against count mode, in which the same HTE read-level outputs are aggregated by simple averaging instead of being mapped to frequency by the site-level estimator. This comparison tests whether low-coverage methylation frequency can be estimated more accurately from the read-level probability distribution than by averaging read-level calls. Learned estimation consistently improves site-level Pearson correlation across all four samples, with absolute gains of 0.014–0.022 at 5× and 0.019–0.025 at 10× coverage. The improvement is concentrated in the low-coverage range, where read-level errors and bias cannot be averaged out and the shape of the read-level evidence distribution carries the most additional information; at full sequencing depth it diminishes to ≤ 0.008 (and to <0.001 on HG001), where simple averaging naturally saturates as hundreds of reads cover each site (Table S10). At full depth, count-mode correlations of 0.949, 0.968, 0.950, and 0.934 for HG001–HG004 changed to 0.949, 0.970, 0.954, and 0.942 after learned estimation (Table S10).

**TABLE 1.** Ablation of the site-level estimation module. Site-level Pearson correlation (*r*) with and without learned estimation at 5× and 10× coverage. Δ: absolute improvement from the estimation module. Full-depth values are reported in Table S10.

|  | 5× |  |  | 10× |  |  |
|---|---|---|---|---|---|---|
| Sample | w/o | w/ | Δ | w/o | w/ | Δ |
| HG001 | 0.906 | 0.920 | 0.014 | 0.913 | 0.932 | 0.019 |
| HG002 | 0.921 | 0.937 | 0.016 | 0.928 | 0.950 | 0.022 |
| HG003 | 0.899 | 0.917 | 0.018 | 0.908 | 0.931 | 0.023 |
| HG004 | 0.888 | 0.910 | 0.022 | 0.898 | 0.923 | 0.025 |

The estimation gain, broken down by genomic region (HG002, full depth 84.4×), is strongly region-dependent (Figure 5a–c; per-region values in Table S11). Learned estimation improves both Pearson *r* and RMSE in all sixteen regions. The largest Pearson gains appear in structurally heterogeneous repeat elements: the *Others* category (catch-all for low-complexity and unclassified repeats) improves by Δ*r* = 0.0129, followed by Simple repeats (0.0097) and SINE elements (0.0087). In these regions, read-level probabilities are noisy and broadly distributed, so modeling their full distribution together with the neighboring-CpG context produces more accurate site frequencies than thresholding and averaging. Intergenic regions (0.0073) and CpG shelves (0.0061) also improve markedly, and among singleton CpG sites, where local context is sparse, the gain (0.0065) exceeds that for non-singleton sites (0.0052). Naive averaging is less stable at singleton sites because fewer reads contribute to each site estimate. The smallest Pearson gains fall in the near-binary contexts: Promoters (0.0021), Exons (0.0025), CpG islands (0.0027), and CpG shores (0.0028). Across all evaluated sites, Pearson *r* increased from 0.9639 to 0.9698 (Δ*r* = 0.0059). Genes, introns, LINEs, and LTRs showed intermediate gains of 0.0045, 0.0051, 0.0052, and 0.0057, respectively (Table S11).

**FIGURE 5.**
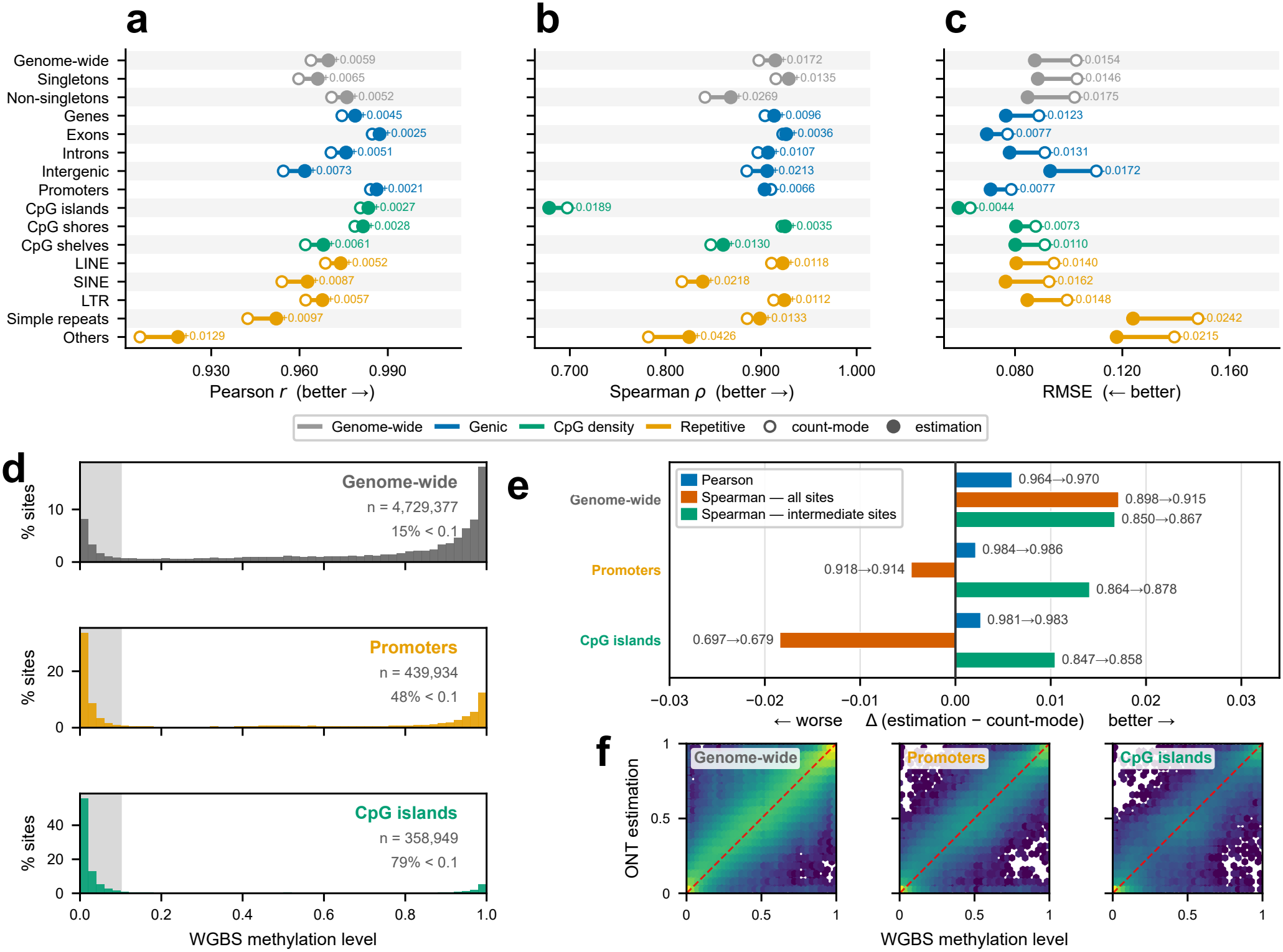
Site-level estimation gain per genomic region for PyraMeth (HG002, R10.4.1 5 kHz, full depth 84.4×, chromosome 1). **a–c** Per-region change from count mode (count-based read-probability averaging; open circles) to the full PyraMeth estimation (filled circles) for Pearson *r*, Spearman *ρ*, and RMSE; arrows mark the direction of improvement. **d** WGBS methylation-level distributions for genome-wide sites, promoters, and CpG islands; the gray band marks near-zero methylation (< 0.1). **e** Metric changes for the same scopes, including Spearman over intermediate-methylation sites (WGBS level 0.1–0.9). **f** PyraMeth versus WGBS methylation frequency for the same three scopes.

Spearman *ρ* improves across nearly all regions but dips in CpG islands (−0.019) and promoters (−0.005), where 79% and 48% of sites, respectively, have WGBS methylation below 0.1, versus 15% genome-wide (Figure 5d). The tie-sensitive rank statistic registers reordering among these near-zero values even when Pearson and RMSE improve. Restricting the analysis to WGBS levels of 0.1–0.9 restores Spearman gains in every region, including CpG islands (+0.011) and promoters (+0.014) (Figure 5e,f).

For the three scopes (genome-wide, promoters, and CpG islands; *n* = 4.73M, 0.44M, and 0.36M CpGs), the all-site Spearman *ρ* against WGBS is 0.915, 0.914, and 0.679 (Figure 5f). Learned estimation therefore improves discrimination among values in the intermediate range; the occasional all-site Spearman dip is confined to sites whose ordering is dominated by near-zero methylation values.

### 2.6 Performance on an independent low-coverage MinION dataset

Because PyraMeth’s gains were largest at low coverage on benchtop PromethION data, we tested whether the same pattern persisted in an independent MinION run. The HG002 R10.4.1 5 kHz model, trained exclusively on benchtop PromethION reads, was applied without retraining to an independent HG002 dataset sequenced on a portable MinION flowcell (R10.4.1, 5 kHz)[34] and base-called with the identical Dorado model and settings. The run reached a genome-wide mean coverage of only 2.9×, an order of magnitude below the benchtop runs used elsewhere in this study (52–84×) and below even our lowest subsampling point. Methylation frequencies were benchmarked genome-wide against the same ONT Open Data HG002 WGBS ground truth (CpG sites with ≥ 5× coverage; Table S12).

Even at this low coverage, PyraMeth gave the highest Pearson and Spearman correlations and the lowest RMSE of the four callers (*r* = 0.911, *ρ* = 0.813, RMSE = 0.143; *n* = 9.2 × 10^5^ sites), leading the next-best comparator by 0.019 in Pearson (Rockfish, *r* = 0.893), by 0.041 in Spearman (DeepMod2, *ρ* = 0.772), and reducing RMSE by 13% (versus 0.165 for Rockfish). The Spearman margin at this coverage, in contrast to the near-ties seen at high coverage, is consistent with PyraMeth’s gain concentrating at intermediate methylation levels, where simple read averaging is least reliable. At 2.9× coverage, PyraMeth used the smallest model of the four callers and achieved the highest Pearson and Spearman correlations and the lowest RMSE.

### 2.7 Runtime and resource use on server and laptop hardware

Among standalone methylation callers, PyraMeth combines the fastest runtime with a compact parameter count (Table S13). At 1.48 M parameters, it is 23-fold smaller than Rockfish and similar in size to DeepMod2 (1.23 M), yet completes inference on 40,000 HG002 reads in 5:28, 29.8% faster than Rockfish (7:47) and 36.8% faster than DeepMod2 (8:39). The fixed-length input eliminates dynamic masking overhead, downsampling reduces to static tensor reshapes, and the compact parameter count supports larger per-GPU batch sizes, collectively reducing wall-clock time. Peak resident set size is 4.7 GB, substantially lower than DeepMod2 (19.4 GB) and modestly above Rockfish (3.2 GB). A CPU fallback is available for environments without a dedicated GPU (wall-clock 2 h 30 m on approximately 87 cores; Table S14). Dorado performs methylation calling jointly with basecalling; its total pipeline time (23:39) therefore reflects basecalling and is not directly comparable to standalone callers. PyraMeth’s site-level agreement with WGBS at 5× coverage matches that of Dorado at 20× and of Rockfish and DeepMod2 at substantially higher coverage (18× and 39×, respectively; Table S15), so comparable methylation estimates are obtained from far less sequencing and a correspondingly faster overall run.

After the low-coverage MinION evaluation, we tested whether the same model could run under the memory and power constraints expected at the point of sequencing, rather than only on servers. We ran read-level inference on the same 40,000-read HG002 workload used for the resource comparison (Table S13) on three platforms, a 4-GPU RTX 3080 Ti server (data-parallel) and two consumer laptops (RTX 4060 and RTX 1650), logging GPU board power at 1 Hz with `nvidia-smi` (Table S16). Both laptops completed the workload on a single laptop GPU within a small power envelope: the RTX 4060 averaged 22.8 W (26.0 W peak), about 1/40 of the server GPUs’ 916 W aggregate board draw, and even CPU-only inference on the same laptop ran within 15.1 W. The server was fastest by a wide margin (124.7 versus 4.0 and 2.5 reads s^*−*1^ on the laptop GPUs and 0.3 reads s^*−*1^ CPU-only), suiting high-throughput batch processing. For energy, however, the 1.48 M-parameter model gains little from multi-GPU data parallelism, so the RTX 4060 laptop GPU was the most energy-efficient configuration tested (5.69 J read^*−*1^, below the server’s 7.35 J read^*−*1^), with CPU-only an order of magnitude higher (60.15 J read^*−*1^). The MinION benchmark established performance on independent low-coverage data, and the hardware measurements showed that offline inference could run on consumer laptop hardware under the tested workload (Figure 6). These measurements characterize offline resource use; they do not test streaming throughput or whole-system energy during sequencing.

**FIGURE 6.**
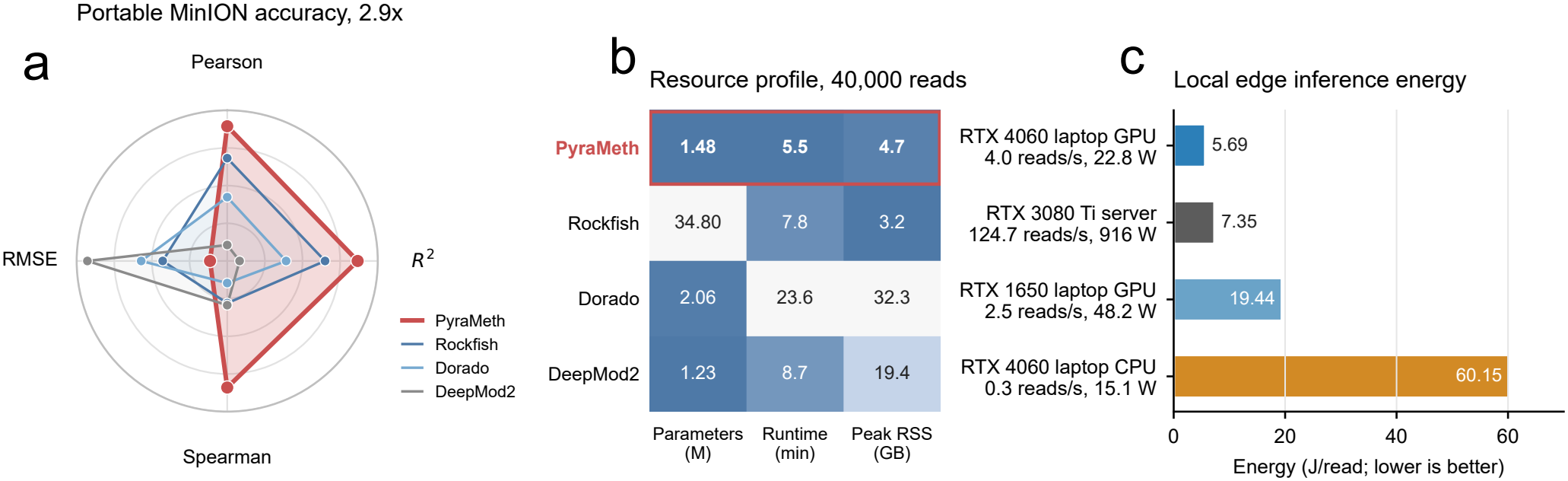
Performance on an independent MinION dataset and hardware resource use. **a** Radar summary of site-level methylation frequency estimation on an independent HG002 MinION flowcell (R10.4.1 5 kHz, 2.9× mean coverage; *n* = 9.2×10^5^ CpG sites). Pearson, *R*^2^, Spearman, and RMSE are shown for the four callers; lower RMSE indicates better performance. Full values are in Table S12. **b** Resource profile on 40,000 HG002 reads, comparing parameter count, runtime, and peak resident set size (Table S13). **c** Energy per read for PyraMeth inference across server and laptop configurations (Supplementary Table S16).

### 2.8 Cross-species evaluation of the human-trained model on mouse data

We also assessed whether a model trained on human data remained informative in mouse CpG contexts. The R10.4.1 5 kHz PyraMeth model (trained exclusively on human HG002) was applied directly to *Mus musculus* C57BL/6 reads and evaluated against WGBS ground truth from Stanojević et al.[29] (Table 2; complete per-depth values in Supplementary Table S8).

**TABLE 2.** Cross-species site-level methylation frequency estimation on *Mus musculus* C57BL/6 (R10.4.1 5 kHz, zero-shot transfer) at 5× and full sequencing depth (52.1×). Pearson (*r*), Spearman (*ρ*), and RMSE are shown; the PyraMeth model was trained on human HG002 only. Bold: best value per column.

|  | 5× |  |  | Full (52.1×) |  |  |
| Method | *r* | *ρ* | RMSE | *r* | *ρ* | RMSE |
|---|---|---|---|---|---|---|
| Dorado | 0.568 | 0.487 | 0.232 | 0.840 | 0.726 | 0.157 |
| DeepMod2 | 0.571 | 0.499 | 0.235 | 0.800 | 0.698 | 0.168 |
| Rockfish | 0.577 | 0.491 | 0.227 | 0.844 | 0.728 | **0.153** |
| PyraMeth | **0.621** | **0.537** | **0.209** | **0.880** | **0.785** | 0.167 |

PyraMeth achieves the highest Pearson and Spearman correlations among the four methods at both coverage depths. At 5×, PyraMeth reaches *r* = 0.621 and *ρ* = 0.537, 7.6% higher in Pearson *r* and 7.6% lower in RMSE (0.209 versus 0.227) than the best comparator (Rockfish, *r* = 0.577), with the remaining methods spanning *r* = 0.568–0.577. At full depth (52.1×), PyraMeth achieves *r* = 0.880, higher than Dorado (*r* = 0.840), DeepMod2 (*r* = 0.800), and Rockfish (*r* = 0.844). PyraMeth holds the highest Pearson and Spearman correlation at every depth (Supplementary Table S8). At high depth Rockfish achieves a lower RMSE (0.153 versus 0.167 at full depth). This difference may reflect, at least in part, calibration of the site-level estimation module on human WGBS/EM-seq methylation levels; whether species-matched calibration reduces the gap remains to be tested.

Performance at full depth (*r* = 0.880) is lower than on human GIAB samples (maximum *r* = 0.970 on HG002). This remaining gap is consistent with evolutionary divergence in CpG flanking-sequence composition and the absence of mouse-specific training data. Overall, the human-trained model remained informative on mouse data.

### 2.9 Regulatory-region and haplotype-resolved methylation analyses

We examined whether PyraMeth’s site-level estimates captured biological patterns beyond genome-wide summary metrics. We first analyzed GM12878 ATAC-seq peaks and ENCODE enhancer-like cCREs[35] for HG001. PyraMeth had the lowest MAE and RMSE and the largest fraction of predictions within 0.20 of the EM-seq reference in accessible chromatin, proximal enhancer-like signatures (pELS), and distal enhancer-like signatures (dELS; Supplementary Figure S8). Its MAE was 0.152, 0.145, and 0.149 in these three contexts, respectively, and its corresponding RMSE was 0.192, 0.184, and 0.192. PyraMeth also had the lowest median absolute error in both enhancer classes and tied Dorado in ATAC peaks. These results support improved quantitative accuracy across accessible chromatin and enhancer-like regulatory elements.

At the region level, a separate shared-CpG analysis of the HG001 5× condition using MethyLasso[36] showed that PyraMeth had the highest UMR precision (0.898) and the highest DMV region F1, base-pair F1, and base-pair Jaccard among the four callers (Supplementary Figure S9). This descriptive single-replicate analysis showed that the site-level advantage also affected selected low-methylation region metrics.

Promoter-level aggregation provided a functional test in the matched HG001/GM12878 system. Among 1,296 cCRE promoter-like signature (PLS) promoters evaluated on identical CpG sites, PyraMeth had the highest methylation-state accuracy (0.966), macro-F1 (0.950), and macro-precision (0.966). When low promoter methylation was used as an operational marker of cCRE-PLS activity across all eligible promoters, PyraMeth also achieved the highest recall (0.560) and F1 (0.553) among the four nanopore callers (Supplementary Figure S10). This context-specific analysis supports more accurate promoter methylation estimates and improved identification of low-methylation PLSs; it is not intended to establish the lowest continuous methylation error across all promoters.

We then tested whether PyraMeth calls support allele-specific methylation analysis within the human benchmark. We used HG002 R10.4.1 5 kHz reads phased with Clair3[37] and WhatsHap[38]. Across 40 chromosome 1 imprinted control regions from the genome-wide imprintome[39], 8 showed a between-haplotype methylation-frequency difference of at least 0.3 in the expected parent-of-origin direction. At the maternally imprinted *DIRAS3* locus, one haplotype was densely methylated whereas the other was near-unmethylated across the CpG-island promoter (Supplementary Figure S11), and the phased-read differential region coincided with the annotated imprinted interval and bulk WGBS signal. This locus provides an application example; systematic benchmarking against haplotype-resolved bisulfite data or an established imprinting reference remains necessary.

## 3 DISCUSSION

This study identifies site-level inference, rather than read classification alone, as the limiting step in low-coverage nanopore methylation profiling. When only a few reads cover a CpG, averaging their outputs restricts the estimate to a small set of values and propagates sampling variance and read-level error. PyraMeth instead learns a mapping from the distribution of read probabilities and neighboring-CpG evidence to a continuous site frequency. The same-encoder ablation supports this task reformulation: learned estimation adds 0.014–0.022 in Pearson *r* at 5× coverage, but no more than 0.008 at full depth (Table 1). The benefit is therefore greatest where simple aggregation has the least statistical support.

The regional analyses show where site-level estimation contributes most. Estimation gains are largest in heterogeneous repeat and intergenic regions, where read probabilities are broadly distributed, and smallest in near-binary promoter and CpG-island contexts, where averaging already approaches a stable answer (Figure 5). The compact HTE generates the read-level probabilities used by this estimator. Nanopore current encodes methylation across base-dwell fluctuations and successive k-mers spanning the sensing region[22, 31]; progressive temporal integration is consistent with that signal structure. Because the present ablation isolates site inference rather than every encoder component, however, the biological interpretation of individual HTE scales remains a design rationale rather than a separately proven mechanism.

The COLO829 tumor–normal analysis shows how site-level accuracy affects downstream analysis. PyraMeth frequencies agreed with RRBS effect sizes across fixed 1 kb windows (*r* = 0.92) and their direction in 96% of RRBS-differential windows, so the site-level gain propagated to a regional disease contrast without selecting regions from PyraMeth calls. Across 10–50% tumor mixtures at nominal 5× depth, the method also had the lowest site-level error. The estimator receives no site identity or absolute genomic coordinate, was trained on HG002, and was applied to COLO829/COLO829BL without retraining. Its agreement with fraction-matched truth across three admixture levels therefore supports inference from observed read distributions and local CpG context rather than lookup of site-specific training values. Cellular admixture produces intermediate methylation frequencies for which few-read averaging is particularly unstable. Because the evidence comes from one cell-line pair and single-seed in silico mixtures, it supports agreement with RRBS tumor methylation effects rather than diagnostic performance, a detection limit, or direct estimation of an unknown tumor fraction. The measured site frequencies could support future purity estimation, tumor detection, and molecular subtyping, but each task requires evaluation on held-out mixtures and primary tumor specimens.

The independent MinION evaluation and hardware measurements define the tested operating conditions. The independent 2.9× MinION run shows that the low-coverage advantage persists outside the benchtop training data. The 1.48 M-parameter encoder maintains read-level discrimination close to Rockfish and allows 5× PyraMeth data to reach site-level agreement that the evaluated comparators require greater depth to match (Table S15), while laptop measurements show that offline inference can run on consumer GPUs. These results do not demonstrate real-time deployment. The mouse, regulatory-region, and haplotype analyses examine additional biological patterns but remain limited by their single-dataset designs.

Several limitations constrain these findings. PyraMeth is trained for CpG 5mC and does not distinguish 5mC from 5hmC, which can be abundant in some tissues[40]. Both modeling phases were trained on HG002, and evaluation on common, truth-covered CpGs measures conditional frequency accuracy rather than caller-specific genome-wide callability. The five depth-subsampling replicates quantify resampling stability on overlapping reads and sites, not independent biological replication. The 4 kHz experiments use a dedicated model and exclude Rockfish because no public checkpoint is available. Disease evaluation is limited to one tumor–normal cell-line pair; the dilution series uses one seeded in silico mixture at each fraction and cannot define a detection limit, validate tumor-purity estimation, or reproduce the complexity of primary tissue. The mouse and haplotype analyses each rely on a single dataset, and Rockfish has a lower full-depth mouse RMSE. Finally, the hardware experiment measures offline inference and GPU board power, not streaming throughput or whole-system energy during an active MinION run.

PyraMeth treats low-coverage methylation frequency estimation as an explicit read-to-site inference task. Coupling that estimator to compact multi-scale read evidence improves the site-level methylation estimates used in downstream analyses and maintains agreement with RRBS tumor–normal effects under reduced tumor purity. Future studies should test these site-level estimates as inputs for tumor-purity estimation, detection, and molecular subtyping. The next step is prospective evaluation in primary tumor tissues, followed by testing across additional chemistries, cohorts, and active sequencing workflows.

## 4 METHODS

### 4.1 Datasets and methylation ground truth

Human nanopore sequencing data were obtained from the ONT Open Data project (https://epi2me.nanoporetech.com/). We used R10.4.1 5 kHz reads for four GIAB reference samples: HG001, HG002, HG003, and HG004[41] (release `giab_2023.05`; AWS S3: `s3://ont-open-data/giab_2023.05/`), with per-sample sequencing depths of approximately 72.7×, 84.4×, 67.8×, and 59.5×, respectively. Raw POD5 files were base-called with Dorado[42] (v0.7.1) using the model dna_r10.4.1_e8.2_400bps_sup@v5.0.0 with the `-emit-moves` flag to retain move-table signal-to-sequence alignments. Reads were aligned to the human reference genome CHM13 v2.0[43] using minimap2[44].

For cross-chemistry evaluation, R10.4.1 4 kHz reads for HG002, HG003, and HG004 were also obtained from the same project (release `giab_lsk114_2022.12`; AWS S3: `s3://ont-open-data/giab_lsk114_2022.12/`), with sequencing depths of approximately 65.3×, 75.2×, and 60.1×, respectively. These reads were base-called with Dorado v0.7.1 using dna_r10.4.1_e8.2_400bps_sup@v4.1.0 with the `-emit-moves` flag and aligned to CHM13 v2.0[43] using minimap2[44].

Ground-truth methylation frequencies were derived from WGBS or enzymatic methyl sequencing (EM-seq) data processed through the nf-core methylseq pipeline[45] (Bismark[46] v0.24.0, `-comprehensive true -cytosine_report true`). For HG002, WGBS reads were obtained from the ONT Open Data project (release `gm24385_mod_2021.09`; AWS S3: `s3://ont-open-data/gm24385_mod_2021.09/bisulphite/`); for HG001, HG003, and HG004, EM-seq data were downloaded from the SEQC2 EpiQC study[18] (GEO accession GSE186383). Where multiple replicates were available, per-site methylation frequencies were averaged, and only sites with at least 5× coverage in all replicates were retained. For read-level training, a site was labeled 1 (methylated) if the WGBS/EM-seq methylation frequency was ≥ 0.95 on both the forward and reverse strands simultaneously, and labeled 0 (unmethylated) if the frequency was 0 on both strands. This threshold was selected to exclude partially methylated sites while retaining a sufficient number of high-confidence positive examples. All other sites were excluded from binary classification but retained for site-level estimation in Phase 2, where the regression target is the continuous per-site WGBS/EM-seq methylation frequency. To prevent data leakage, chromosome 1 was held out from all training and reserved for evaluation. In Phase 2, the site-level estimation module was trained on all chromosomes except chromosomes 1 and 3, with chromosome 3 used solely as the validation set for early stopping.

To assess cross-species generalization, R10.4.1 5 kHz nanopore sequencing data for *Mus musculus* (C57BL/6) were obtained from the dataset published by Stanojević et al.[29]. Raw reads were base-called with Dorado v0.7.1 using the same model and settings as for the human R10.4.1 5 kHz samples (dna_r10.4.1_e8.2_400bps_sup@v5.0.0, `-emit-moves`) and aligned to GRCm39 (Genome Reference Consortium Mouse Build 39, downloaded from GENCODE[47]; https://www.gencodegenes.org/) using minimap2[44]. WGBS ground-truth methylation frequencies for *M. musculus* were likewise obtained from Stanojević et al.[29]. The PyraMeth R10.4.1 5 kHz model, trained exclusively on HG002, was applied to mouse reads without any species-specific fine-tuning or retraining.

To assess generalization to portable sequencing, R10.4.1 5 kHz nanopore reads for HG002 generated on a portable MinION flowcell were obtained from Jayasooriya et al.[34]. Raw reads were base-called with Dorado v0.7.1 using the same model and settings as the benchtop human R10.4.1 5 kHz samples (dna_r10.4.1_e8.2_400bps_sup@v5.0.0, `-emit-moves`) and aligned to CHM13 v2.0[43] with minimap2[44]. The HG002 model, trained on benchtop PromethION reads, was applied without retraining, and per-site frequencies were evaluated genome-wide (all chromosomes) against the ONT Open Data HG002 WGBS ground truth, retaining CpG sites with ≥ 5× coverage in both assays.

To assess PyraMeth on cancer-derived methylation patterns, we also analyzed the COLO829 cutaneous melanoma cell line together with its patient-matched normal lymphoblastoid line COLO829BL. R10.4.1 5 kHz nanopore reads for both samples were obtained from the ONT Open Data project (release `colo_2024.03`; https://epi2me.nanoporetech.com/colo-2024.03/), base-called with Dorado[42] v0.7.1 using dna_r10.4.1_e8.2_400bps_sup@v5.0.0 (`-emit-moves`) and aligned to CHM13 v2.0[43] with minimap2[44], following the identical procedure used for the GIAB samples. Matched reduced-representation bisulfite sequencing (RRBS) data for both cell lines (five replicates each) were obtained from the ONT RRMS dataset (release `rrms_2022.07`; https://epi2me.nanoporetech.com/rrms2022.07/; AWS S3: `s3://ont-open-data/rrms_2022.07/`). Because these RRBS libraries were prepared in the post-bisulfite adaptor tagging (PBAT) orientation, the raw reads were re-aligned to CHM13 v2.0 from FASTQ through the same nf-core methylseq pipeline[45] (Bismark[46] v0.24.0) with the `-pbat` and `-rrbs` options to obtain CHM13-coordinate methylation calls. Per-replicate CpG reports were converted to bedMethyl, intersected within each sample group, and pooled into the reference set. As for the GIAB samples, only CpG sites with ≥ 5× coverage in both the nanopore and bisulfite data were retained for site-level evaluation.

### 4.2 Signal preprocessing and feature extraction

For each base-called read, the Dorado-generated move table was used to align the raw ionic-current trace to the reference genome. Reads were segmented into windows of 21 nucleotide positions, each standardized to exactly *S* = 15 signal samples (total *T* = 21 × *S* = 315 samples per window), centered on the target CpG site. Per-base signal segments with fewer than *S* samples were symmetrically zero-padded on both sides; segments with more than *S* samples were reduced to *S* evenly-spaced values drawn at indices ⌊*j*(*L*−1)/(*S*−1)⌋ for *j* = 0, …, *S*−1, where *L* is the original segment length. Because each base segment is resampled independently to a fixed *S*, this per-base representation is invariant to the absolute sampling rate; the R10.4.1 4 kHz model uses the identical *S* = 15 windowing. Signal values were normalized per-read using median absolute deviation (MAD) scaling: 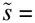 (*s* − median(*s*))/(1.4826 · MAD(*s*)), providing robustness to outlier current spikes. Bases at each position were encoded as IUPAC (International Union of Pure and Applied Chemistry) nucleotide indices drawn from a vocabulary of size 16 (A, C, G, T, and 12 ambiguity codes).

To encode local CpG density, a binary *singleton* indicator was computed for each target CpG site: a value of 1 denotes the absence of any other CpG within a 10-bp flanking window centered on the target, and 0 denotes the presence of at least one neighboring CpG within that window. This feature captures the distinct signal and methylation properties of isolated versus clustered CpG sites and is supplied to the read-level classifier as a static auxiliary input.

### 4.3 Model architecture

The individual components of the two-phase PyraMeth framework (Figure 1) are described in detail below.

#### 4.3.1 Feature extraction

Let **s** ∈ R^*B×T*^ denote the MAD-normalized signal sequence for a batch of *B* windows (*T* = 315), and **k** ∈ Z^*B×T*^ the corresponding IUPAC nucleotide index sequence, where each time step *t* is assigned the nucleotide index of the position it belongs to. Each time step is tokenized by concatenating the scalar signal value with a trainable nucleotide embedding of dimension *d*_*e*_ = 4, yielding *C* = 1 + *d*_*e*_ = 5 feature channels:

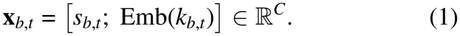

Channel-specific embeddings **e**_*c*_ ∈ R^*D*^ scale each feature channel by scalar multiplication, and absolute sinusoidal positional encoding (APE) is then added:

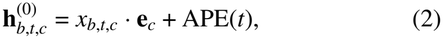

where *D* = 128 is the model dimension and APE(*t*) encodes the absolute index *t* using sinusoids of geometrically spaced frequencies. APE at this stage anchors each token to its absolute location within the global signal trace, providing a fixed reference frame that is preserved through subsequent downsampling. A learnable *[CLS]* token is prepended per channel, and the initial token matrix is

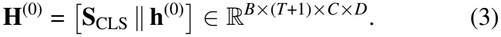

#### 4.3.2 Hierarchical Temporal Encoder (HTE)

Motivated in part by the progressive multi-scale processing used in the multi-scale token-mixing transformer (MTM)[48], the HTE processes the 315-sample signal window through four sequential downsampling stages (ratios [2, 2, 2, 2], effective 16×) interleaved with channel-parallel temporal attention blocks, progressively compressing the temporal dimension to capture methylation-relevant features at multiple scales[22, 31]. A learnable *[CLS]* token, prepended at every block and never downsampled by the pooling layers, accumulates cross-scale context and is used as the final read-level representation.

##### Hierarchical masked concatenation pooling

Four sequential downsampling stages (ratios [2, 2, 2, 2], effective downsampling 16×) are interleaved between attention blocks. For downsampling ratio *r*, the time axis is partitioned into non-overlapping windows of length *r*. Within each window, max-pooling and mean-pooling are applied exclusively over valid (non-padded) positions:

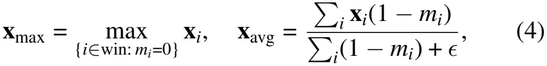

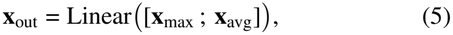

where *m*_*i*_ ∈ {0, 1} is the padding mask. Replication padding is applied before pooling when the sequence length is not divisible by *r*, avoiding zero-value artifacts at block boundaries. Max-pooling is preferred alongside mean-pooling because 5mC deflections manifest as localized current peaks that mean pooling alone would attenuate.

##### Channel-parallel temporal attention with scale-adaptive positional encoding

Temporal self-attention is computed independently for each channel *c*. Each Token Mixing block contains two stacked temporal attention layers (model dimension *D* = 128, single-head, feed-forward expansion factor 4) followed by a feed-forward network. The temporal-attention branches use RMSNorm and LayerScale, with dropout applied to the attention weights (*p* = 0.2); the feed-forward branch uses LayerNorm, LayerScale, and DropPath (*p* = 0.2). Within each attention layer, rotary positional encoding (RoPE)[49] is applied to the query and key projections before the dot-product is computed:

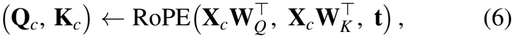

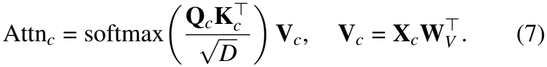

After each downsampling stage, the position indices **t** passed to RoPE are updated to the timestamp of the first sample in each pooled window. RoPE therefore encodes relative distances at the granularity appropriate to the current scale automatically. This is complementary to the APE applied once at the input stage: APE provides each token with a fixed global position reference that persists across all scales, while RoPE adapts its relative-distance modeling to the resolution of each block. Residual connections are used in both sub-layer types. The feed-forward network expands the representation from *D* to 4*D*, applies GELU (Gaussian Error Linear Unit) activation, and projects it back to *D*.

#### 4.3.3 Read-level classifier

Following the final attention block, the *[CLS]* embeddings across all *C* channels are aggregated by element-wise max-pooling: 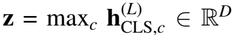. The singleton indicator *v* is appended to **z**, and the concatenated vector is passed through a two-layer MLP with GELU activation and dropout (*p* = 0.2) to produce two class logits. A softmax layer converts these logits to the unmethylated and methylated class probabilities, *p*_0,*b*_ and *p*_1,*b*_, respectively; the read-level methylation probability is defined as *p*_*b*_ = *p*_1,*b*_. The training objective is specified in the Training strategy section.

#### 4.3.4 Site-level frequency estimation

The second phase realizes the distribution-to-frequency mapping: a site-level estimator that maps the HTE read-level outputs at each CpG directly to its methylation frequency, trained independently after the read-level encoder. Model-based site estimation of this kind was introduced for PacBio CCS reads in our previously published ccsmeth[32] (a BiGRU with attention over the per-site read-probability histograms of a CpG and its neighbors); PyraMeth adapts this strategy for R10.4.1 nanopore reads, where the evidence derives from raw ionic-current signals and low coverage makes direct averaging particularly unstable, retraining the estimator here on R10.4.1 nanopore data. For each CpG site, the HTE methylation probabilities of all reads covering the site are summarized as an *L*_2_-normalized 20-bin histogram over [0, 1], preserving the full distribution of read-level probabilities rather than its mean alone. To exploit the spatial correlation of methylation between neighboring CpGs, each target site is modeled together with its *L*_*s*_ = 11-site neighborhood: the target and the five nearest covered CpG sites on each side (sites with coverage ≥ 4 serving as neighborhood anchors, so that very low-coverage sites do not contaminate their neighbors’ context). For neighborhood position *t*, the input feature **f**^(*t*)^ ∈ R^21^ concatenates that site’s probability histogram with its genomic distance to the target. The 11-site sequence is processed by a bidirectional GRU (hidden size *H* = 32), and a Bahdanau-style attention layer[50] computes an attention-weighted context vector:

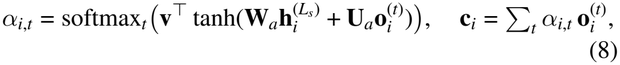

where *i* indexes the target site, *t* ∈ {1, …, *L*_*s*_} indexes the *L*_*s*_ = 11 neighborhood positions, 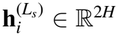 is the final concatenated BiGRU hidden state and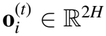 are the per-position BiGRU outputs. A linear layer projects the context vector **c**_*i*_ directly to the estimated methylation frequency of the target site. At inference, the linear output is clipped to [0, 1] to obtain a valid methylation-frequency estimate. At inference, the estimator receives relative distances only; chromosome, absolute genomic coordinate, CpG identifier, and reference methylation frequency are not provided as input features.

### 4.4 Training strategy

#### Phase 1: Read-level training

The HTE model was trained on the HG002 training set (all chromosomes except chromosome 1) using approximately 30 million read-site pairs sampled at 10× sequencing coverage per site. The read-level classifier was trained with a class-weighted cross-entropy loss:

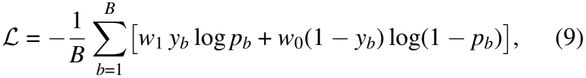

where *y*_*b*_ ∈ {0, 1} is the binary label (*y*_*b*_ = 1 for methylated sites with *f*_BS_ ≥ 0.95 on both strands; *y*_*b*_ = 0 for unmethylated sites with *f*_BS_ = 0), *p*_*b*_ the predicted methylation probability, and *w*_0_, *w*_1_ are class-level weights (default *w*_0_ = *w*_1_ = 1). Parameters were optimized with Adam (learning rate 10^*−*3^; default *β* values) and a ReduceLROnPlateau scheduler (factor 0.1, patience 0), with early stopping based on validation loss on a randomly held-out 1% subset (batch size 512).

#### Phase 2: Site-level estimation

After Phase 1 convergence, the trained HTE was applied to all HG002 reads from chromosomes other than chromosomes 1 and 3 to generate per-read probabilities. These probabilities were used to train the site-level estimation module independently with mean squared error loss, regressing to the WGBS methylation frequency (batch size 2400). Early stopping was applied based on MSE on HG002 chromosome 3 subsampled to approximately 10× coverage.

A dedicated model for R10.4.1 4 kHz chemistry was trained independently using this identical two-phase pipeline on 4 kHz sequencing data from HG002. The complete hyperparameter settings for both training phases are listed in Table S17.

### 4.5 Evaluation

#### Read-level evaluation

Performance was assessed using AUC, area under the precision-recall curve (AUPR), accuracy, sensitivity, specificity, and false discovery rate (FDR) at high-confidence sites (label 0: WGBS/EM-seq methylation frequency = 0; label 1: WGBS/EM-seq methylation frequency = 1). Comparison methods were Dorado (v0.7.1)[42], Rockfish (v0.3)[29], and DeepMod2 (v0.3.1)[28]. Rockfish was run with model `rf-r10.4.1-5kHz-base.pt`; DeepMod2 with `bilstm_r10.4.1_5khz_v5.0`. Dorado methylation calling was performed during basecalling using the official 5mC/5hmC modification model for R10.4.1 5 kHz chemistry (dna_r10.4.1_e8.2_400bps_sup@v5.0.0_5mC_5hmC@v1); for 4 kHz data, the corresponding model dna_r10.4.1_e8.2_400bps_sup@v4.1.0_5mCG_5hmCG@v2 was used.

#### Site-level evaluation

Per-site frequency predictions were compared with matched WGBS, EM-seq, or RRBS ground truth using Pearson correlation (*r*), the coefficient of determination (*r*^2^), Spearman correlation (*ρ*), and root mean square error (RMSE), restricted to CpG sites with at least 5× coverage in both datasets. To assess performance across sequencing depths, nanopore reads were randomly subsampled to 5×, 10×, 20×, 30×, 40×, 50×, 60×, and 70× using rasusa[51] (v2.0.0); reported values are means over five independent subsamplings at each depth. For R10.4.1 4 kHz data, the same subsampling and evaluation protocol was applied, and all methods were evaluated from 5× coverage. Rockfish is excluded from 4 kHz evaluation as no public model exists for this chemistry.

#### Genomic context analysis

Read-level metrics were stratified across genomic contexts on HG002 chromosome 1: CpG density (islands, shores, shelves), CpG multiplicity (singletons versus non-singletons, defined as presence or absence of a neighboring CpG within 10 bp), functional annotation (genes, exons, introns, intergenic, promoters), and repeat element class (LINE, SINE, LTR, simple repeats, other). Annotation tracks were downloaded from the UCSC Genome Browser[52] (T2T CHM13v2.0/hs1).

#### Computational efficiency

Runtime and peak memory were benchmarked on four RTX 3080 Ti GPUs using 40,000 HG002 reads following the protocol of Ahsan et al.[28]. GNU `time` was used to record elapsed wall-clock time and peak resident set size (Max RSS). Dorado performs methylation calling jointly with basecalling in an integrated pass; reported timing therefore reflects the complete basecalling pipeline and is not directly comparable to standalone methylation callers. Timings for PyraMeth, Rockfish, and DeepMod2 reflect standalone methylation inference on pre-basecalled BAM files.

#### Hardware and energy measurements

Hardware performance was assessed by running PyraMeth read-level inference on the same 40,000-read HG002 workload used for the resource comparison on three platforms: a server with four RTX 3080 Ti GPUs (run together in data-parallel mode), an RTX 4060 laptop, and an RTX 1650 laptop, each at several inference batch sizes and, for the RTX 4060, also in CPU-only mode (full results in Table S16). Wall-clock time and peak resident set size were taken from `/usr/bin/time -v`. GPU board power (`power.draw`) was sampled at 1 Hz with `nvidia-smi` from immediately before invocation to 2 s after completion; samples below 2 W or above device-specific ceilings (200 W for the laptop GPUs, 500 W for the server) were discarded as sensor artifacts. Average and peak power were the mean and maximum of the valid samples; gross GPU energy was average power times wall-clock seconds (no idle-power subtraction). Energy per read divided this energy by the number of input reads (*N* = 40,000); energy per call instead divided by the number of output modification calls (*N* = 4,214,062, one per genomic site). All power figures are GPU board-level rather than at-the-wall and exclude CPU, memory, storage, and PSU losses; on the server, the board power of all four GPUs was sampled and summed, so the reported value is the aggregate draw of the four-GPU data-parallel run.

## ACKNOWLEDGEMENTS

The authors thank the ONT Open Data project for open-access GIAB nanopore datasets and the SEQC2 consortium for publicly releasing EM-seq data. Computations were carried out using resources at the High-Performance Computing Centre of Central South University.

## AUTHOR CONTRIBUTIONS

Y.F.X.: Methodology, Software, Validation, Formal analysis, Investigation, Visualization, Writing – original draft. Q.C.G.: Software. T.S., Z.Y.Z. and Y.C.Z.: Data curation, Validation. P.N., S.K.W. and J.X.W.: Conceptualization, Supervision, Funding acquisition, Writing – review & editing. All authors read and approved the final manuscript.

## ETHICS STATEMENT

All analyses used publicly available sequencing datasets generated in prior studies or from established cell lines. No new human participants or animals were enrolled, sampled, or experimentally manipulated, and all data were used within the scope of their public release. Additional ethics approval and informed consent were therefore not required for this secondary analysis.

## DATA AVAILABILITY STATEMENT

R10.4.1 5 kHz nanopore sequencing reads for HG001– HG004 are openly available from the ONT Open Data project (https://epi2me.nanoporetech.com/giab-2023.05/; AWS S3: `s3://ont-open-data/giab_2023.05/`). R10.4.1 4 kHz reads for HG002–HG004 are available from the same project (https://epi2me.nanoporetech.com/askenazi-kit14-2022-12/; AWS S3: `s3://ont-open-data/giab_lsk114_2022.12/`). WGBS data for HG002 are available from the ONT Open Data project (https://epi2me.nanoporetech.com/gm24385-5mc/; AWS S3: `s3://ont-open-data/gm24385_mod_2021.09/bisulphite/`). EM-seq data for HG001, HG003, and HG004 are available from the SEQC2 EpiQC study[18] (GEO accession GSE186383; https://www.ncbi.nlm.nih.gov/geo/query/acc.cgi?acc=GSE186383). R10.4.1 5 kHz nanopore sequencing data and WGBS data for *Mus musculus* C57BL/6 are available from Stanojević et al.[29]. R10.4.1 5 kHz nanopore reads for the COLO829 melanoma cell line and the matched normal COLO829BL are available from the ONT Open Data project (https://epi2me.nanoporetech.com/colo-2024.03/; AWS S3: `s3://ont-open-data/colo_2024.03/`), and the matched RRBS data from the same project (https://epi2me.nanoporetech.com/rrms2022.07/; AWS S3: `s3://ont-open-data/rrms_2022.07/`).

## CODE AVAILABILITY

Source code for PyraMeth is available at https://github.com/YifuXiaoLoveWorld/PyraMeth under the BSD 3-Clause Clear License; an archived snapshot of the submitted version is deposited at Zenodo (https://doi.org/10.5281/zenodo.20640433). A Rust implementation built on LibTorch, supporting inference without a Python runtime, is available on the `rust` branch of the same repository.

## SUPPORTING INFORMATION

Supporting Information is available containing Figures S1–S11, Tables S1–S17, and Supporting Methods.

