## Supplementary Information for "PyraMeth: A Lightweight Framework for Low-Coverage Nanopore 5mC Methylation Quantification"

[*]Correspondence: jxwang@mail.csu.edu.cn

### Table of contents



| | |
|---|---|
| Figure S1 | Per-site 5mC methylation frequency versus WGBS across sequencing depth |
| Figure S2 | Read-level performance across genomic regions |
| Figure S3 | Read-level 5mC detection across GIAB samples and pore speeds |
| Figure S4 | Single-read 5mC methylation across the *HOXA* cluster in COLO829 |
| Figure S5 | PyraMeth DMR recovery relative to RRBS |
| Figure S6 | Four-caller recovery of regional tumor–normal methylation differences |
| Figure S7 | End-to-end recovery of RRBS-defined regional methylation phenotypes at native nanopore depth |
| Figure S8 | Methylation-frequency accuracy within accessible chromatin and enhancer-like cCREs |
| Figure S9 | UMR precision and DMV recovery |
| Figure S10 | Promoter methylation-state and cCRE-PLS activity recovery |
| Figure S11 | Haplotype-resolved methylation at the *DIRAS3* imprinted locus |
| Tables S1–S8 | Complete depth-resolved site-level methylation frequency estimates |
| Table S9 | Read-level 5mC detection performance on HG002 |
| Table S10 | Depth-resolved ablation of the site-level estimation module |
| Table S11 | Region-stratified site-level estimation ablation |
| Table S12 | Portable MinION flowcell site-level methylation frequency estimation |
| Table S13 | Computational resource comparison across methylation callers |
| Table S14 | GPU and CPU inference benchmarks |
| Table S15 | Performance-matched end-to-end pipeline comparison |
| Table S16 | Full edge-hardware inference benchmark |
| Table S17 | Hyperparameters for Phase 1 and Phase 2 training |
| Supporting Methods | Read subsampling, genomic annotations, accessible chromatin, and regional and promoter recovery |

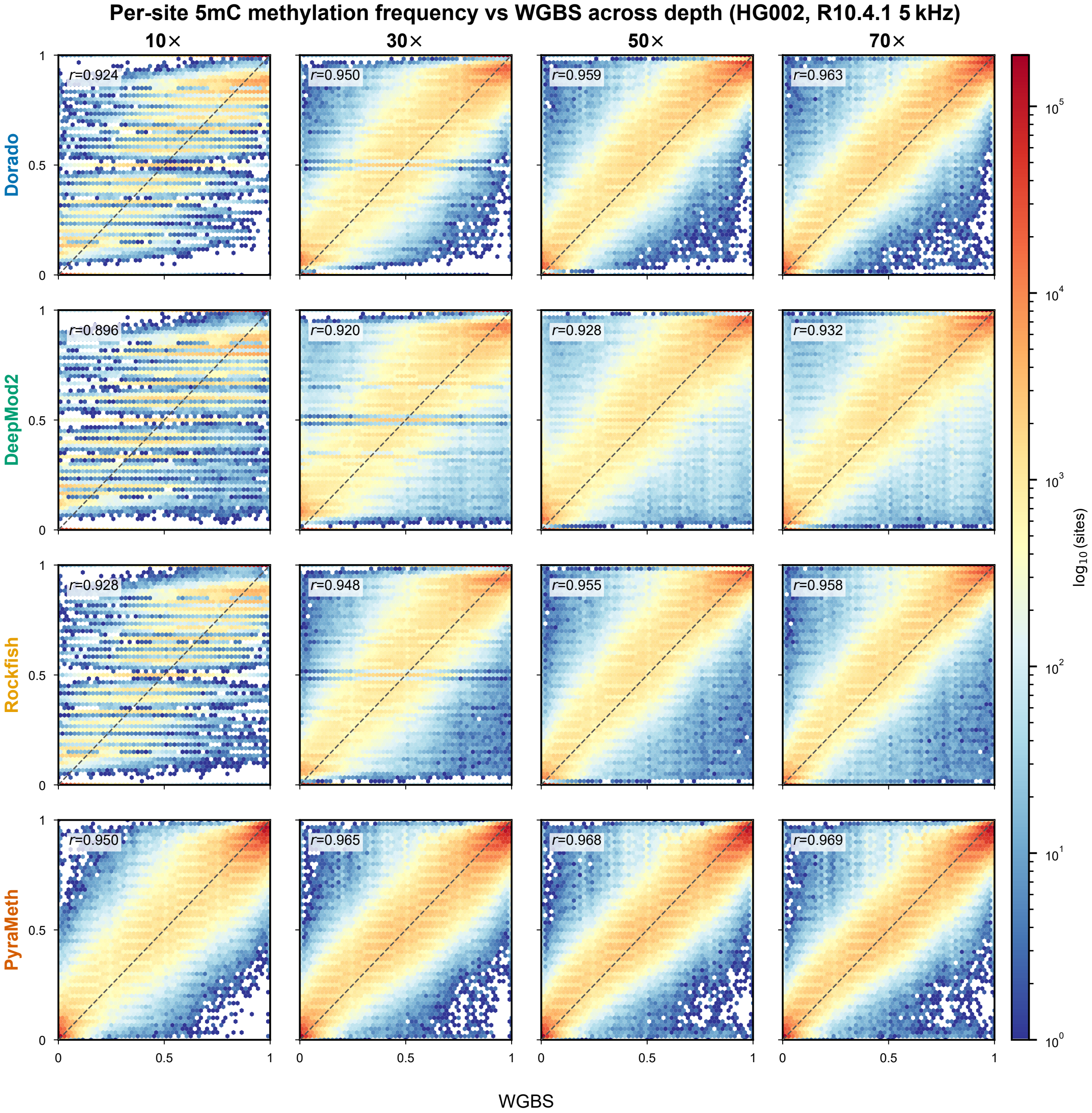


**Figure S1.** Per-site 5mC methylation frequency versus WGBS across sequencing depth (HG002, R10.4.1 5 kHz, chromosome 1). Rows are callers (Dorado, DeepMod2, Rockfish, PyraMeth); columns are subsampling depths (10×, 30×, 50×, 70×). Within each column all callers are scored on the same shared set of subsampled reads and drawn on the same common CpG sites (those covered at $\geq 5\times$ by WGBS and by every caller), so the panels in a column are directly comparable. Each panel plots predicted nanopore methylation frequency ($y$-axis) against WGBS ground truth ($x$-axis); color encodes site density on a $\log_{10}$ scale and the dashed diagonal marks $y = x$. Pearson $r$ (top-left) is the five-replicate site-level value (Supplementary Tables S1–S4).

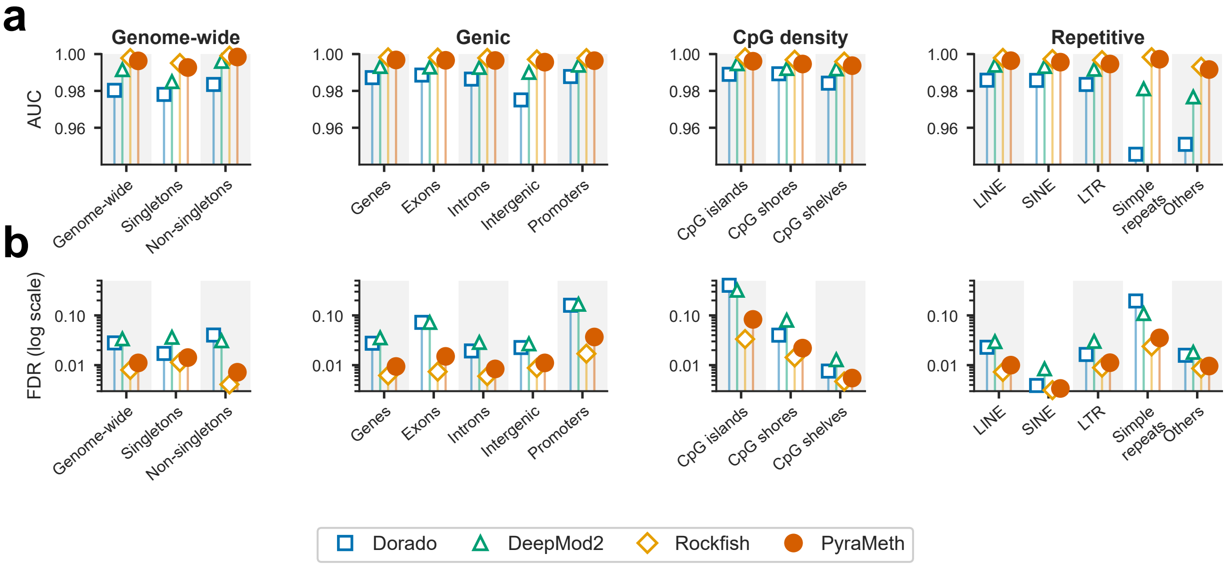


**Figure S2.** Read-level performance across genomic regions (HG002 chromosome 1). **a** AUC and **b** FDR (log scale) for four methods across 16 genomic categories grouped by annotation type. The AUC $y$-axis is restricted to 0.94–1.00 to resolve differences between methods.

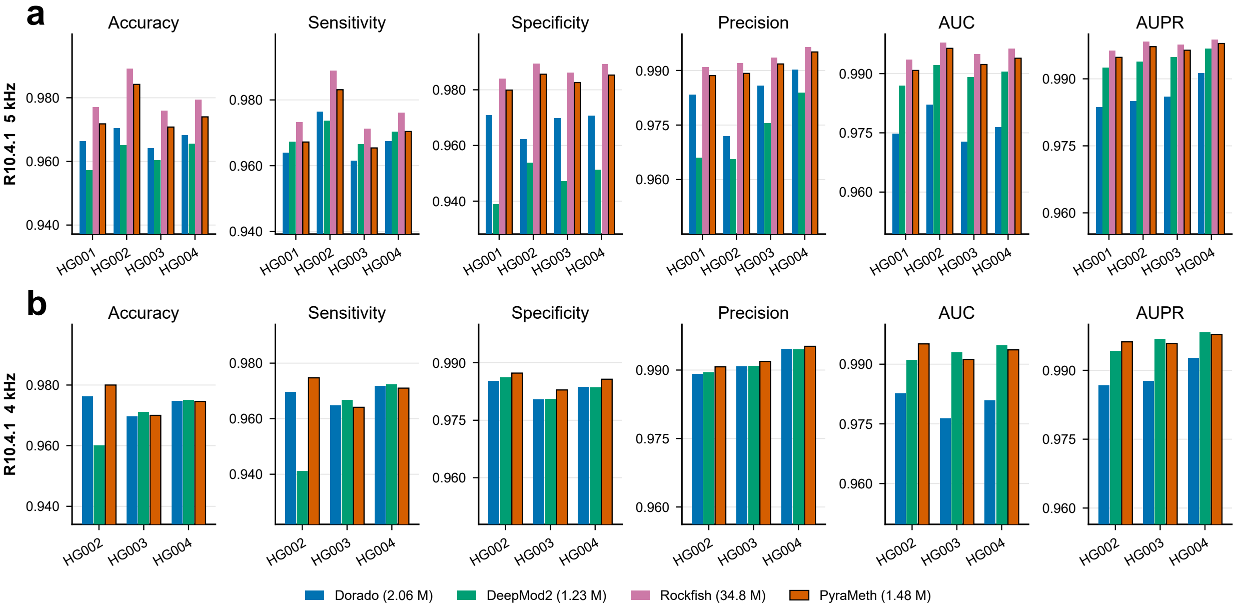


**Figure S3.** Read-level 5mC detection across GIAB samples and pore speeds. Genome-wide grouped bars compare six metrics: accuracy, sensitivity, specificity, precision, AUC, and AUPR. AUC and AUPR are threshold-independent, whereas the remaining metrics are reported at the operating threshold used for read-level calls. FDR is omitted because it is exactly $1 - \text{precision}$ and is therefore redundant with the precision column. **a** R10.4.1 5 kHz, HG001–HG004 $\times$ four callers. **b** R10.4.1 4 kHz, HG002–HG004 $\times$ three callers; Rockfish is omitted because no public 4 kHz model is released. At 4 kHz PyraMeth achieves the highest specificity and precision on every sample, and the highest AUC and AUPR on HG002; DeepMod2 is marginally higher on AUC and AUPR for HG003 and HG004. Bar heights for each metric use independent zoomed $y$-axes to resolve between-method differences. Each panel aggregates between $2.7 \times 10^7$ and $5.0 \times 10^7$ evaluated read–site instances per sample.

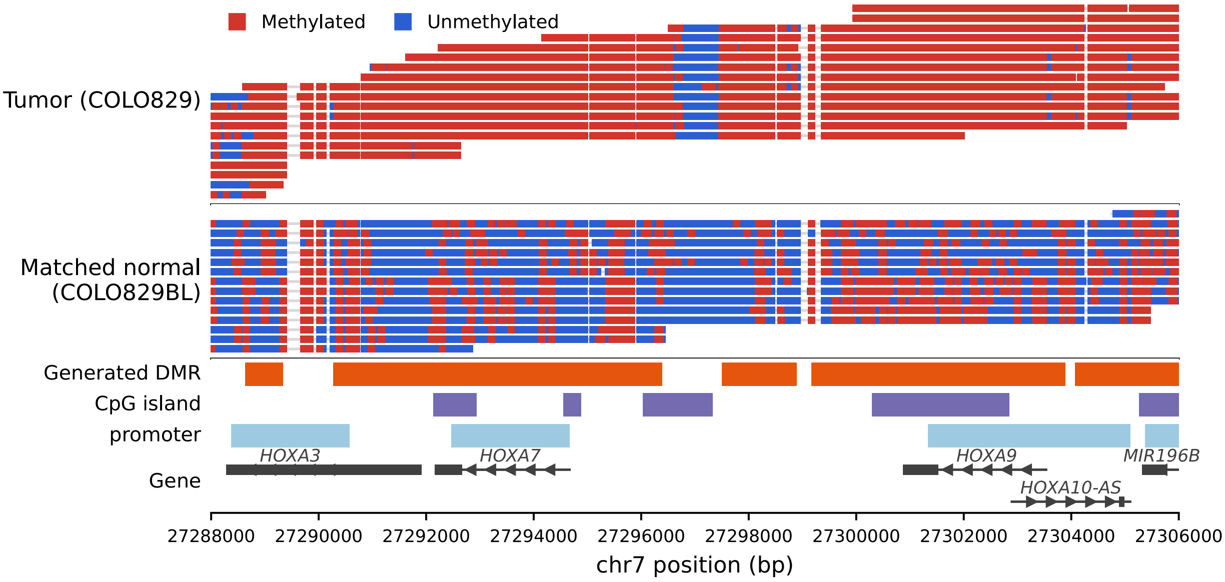


**Figure S4.** Single-read 5mC methylation across the *HOXA* developmental gene cluster (chromosome 7, CHM13v2) in the COLO829 melanoma cell line and its patient-matched normal COLO829BL (R10.4.1 5 kHz), called per read by PyraMeth. **Top two panels:** individual reads (one per row, gray backbone) with each CpG call colored red (methylated) or blue (unmethylated), shown separately for the tumor (COLO829) and the matched normal (COLO829BL). Reads are densely methylated across the cluster in the tumor but predominantly unmethylated in the matched normal, showing a marked tumor–normal difference at this locus. **Lower tracks:** the differentially methylated regions called directly from the PyraMeth frequencies with DSS[1]; UCSC CpG islands; RefSeq promoters; and the gene model (*HOXA3*, *HOXA7*, *HOXA9*, *HOXA10-AS*, and *MIR196B*). The PyraMeth-derived DMRs coincide with the CpG-island promoters of the *HOXA* genes.

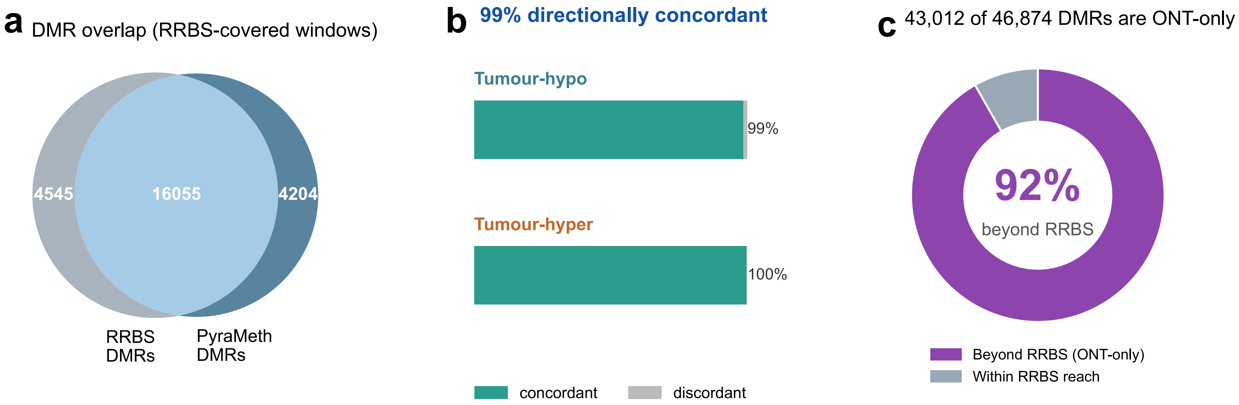


**Figure S5.** PyraMeth DMR recovery relative to RRBS (COLO829 melanoma vs COLO829BL matched normal). **a–b** Independent validation restricted to RRBS-covered fixed 1 kb windows ($\geq 5$ RRBS CpGs): **a** overlap of windows called differential ($|\Delta m| \geq 0.2$) by RRBS and by PyraMeth; **b** direction concordance within the shared set, 99% overall (tumor-hyper 100%, tumor-hypo 99%). **c** Of PyraMeth's 46,874 genome-wide DMRs (called with DSS), 92% lie outside the regions covered by these RRBS data but are covered by genome-wide ONT sequencing; reduced-representation bisulfite sequencing is enriched for CpG-island regions. Panels **a–b** use fixed windows whereas panel **c** counts PyraMeth's called DMR regions, so the two sets of counts are not directly comparable.

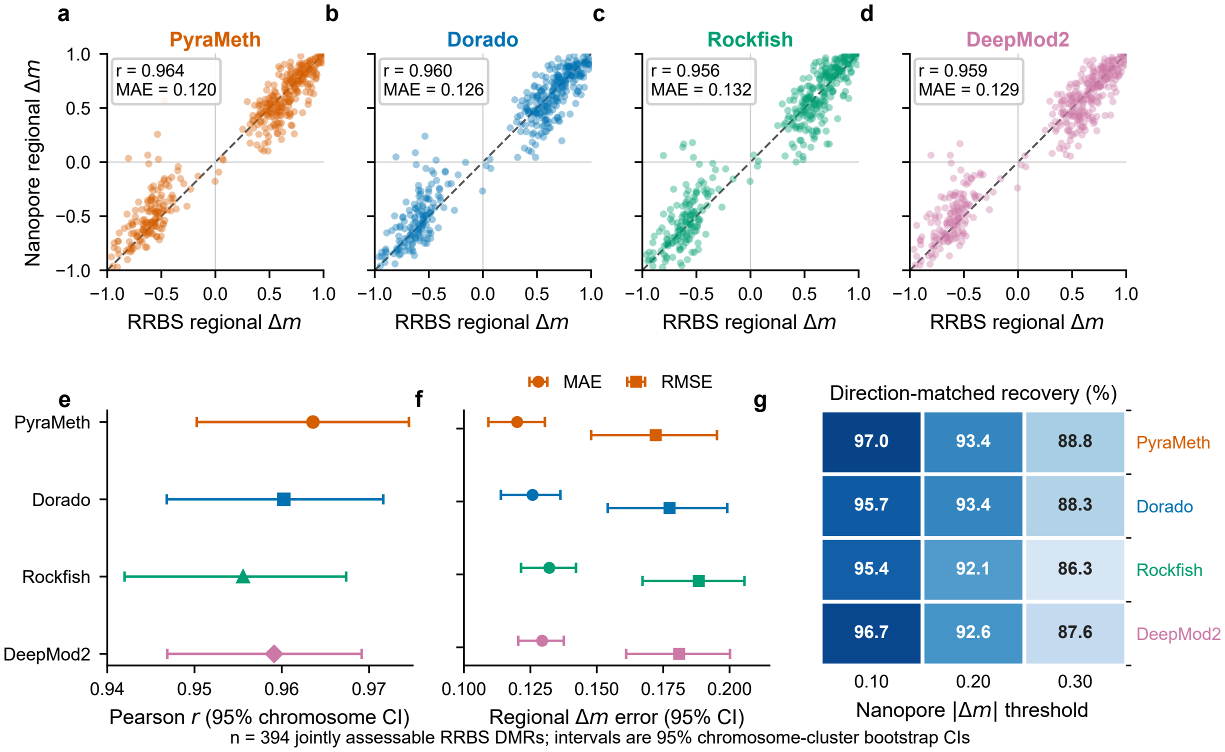


**Figure S6.** Four-caller recovery of regional tumor–normal methylation differences within the shared callable space (COLO829 melanoma versus COLO829BL matched normal). **a–d** Regional methylation difference ($\Delta m$) estimated by PyraMeth, Dorado, Rockfish, and DeepMod2 plotted against RRBS across 394 RRBS DMRs. Regional methylation was calculated as the unweighted mean across CpG dyads; dashed lines indicate $y = x$, and insets report Pearson $r$ and mean absolute error (MAE). **e** Pearson correlation with 95% confidence intervals from 10,000 chromosome-cluster bootstrap resamples. **f** MAE and root mean square error (RMSE), with intervals obtained using the same bootstrap procedure. **g** Heat map of the percentage of RRBS DMRs recovered with matching direction at nanopore $|\Delta m|$ thresholds of 0.10, 0.20, and 0.30; cells report the corresponding percentages. The analysis was restricted to 48,859 CpG dyads covered at $\geq 5\times$ in both RRBS samples and in tumor and normal for every nanopore caller. It therefore measures conditional regional accuracy in the shared callable space rather than genome-wide callability or strict DMR-boundary recovery.

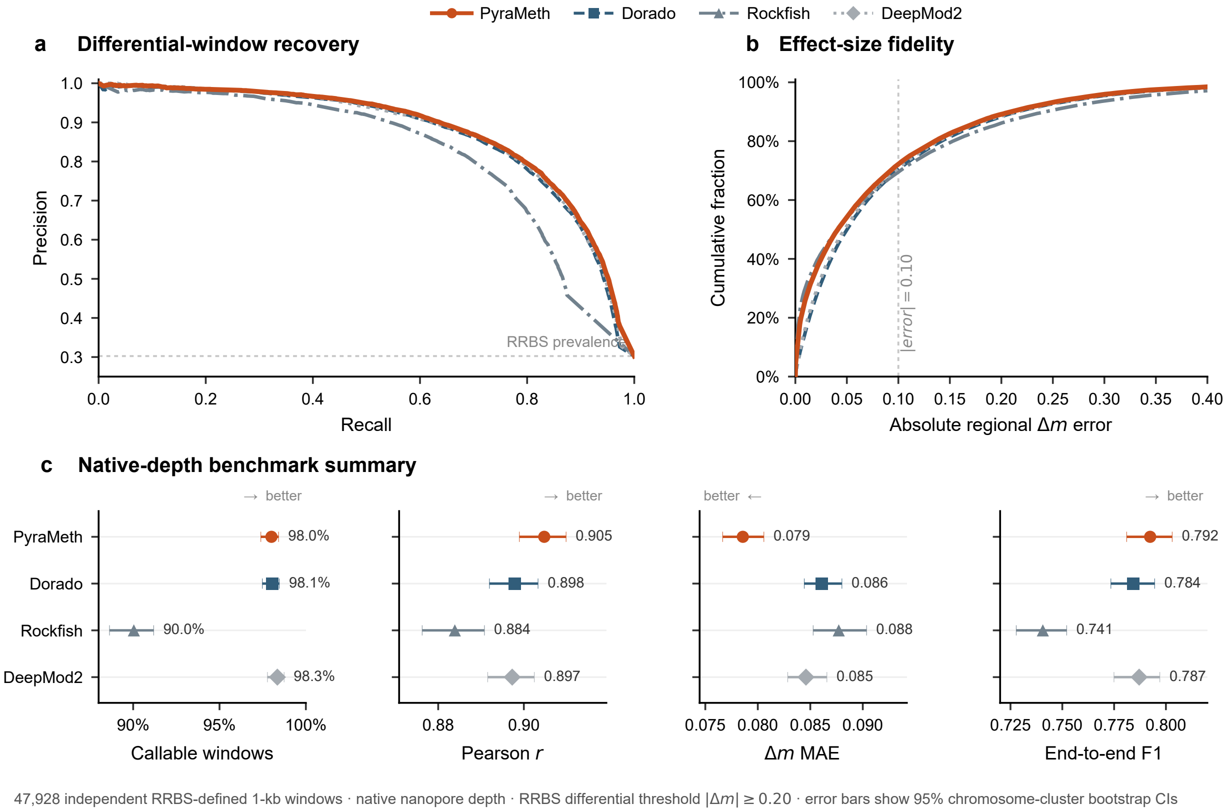


**Figure S7.** End-to-end recovery of RRBS-defined regional methylation phenotypes at native nanopore sequencing depth (COLO829 melanoma versus COLO829BL matched normal). The assessment universe comprised 47,928 fixed 1 kb windows defined independently using 675,261 RRBS CpG dyads covered at $\geq 5\times$ in both samples; each window contained at least five such CpGs. Of these windows, 14,496 were labeled differential by RRBS at $|\Delta m| \geq 0.20$. Nanopore callability was evaluated separately for each caller and required at least five CpG dyads represented in both tumor and normal at native sequencing depth. **a** Precision–recall curves for recovery of RRBS-differential windows. Uncallable windows were assigned a score of zero, so the curves measure end-to-end rather than conditional performance; the dotted line marks the RRBS differential-window prevalence. **b** Empirical cumulative distributions of absolute regional $\Delta m$ error among callable windows; curves farther toward the upper left indicate smaller errors. **c** Caller-specific callability, regional Pearson correlation, mean absolute error (MAE), and end-to-end F1 at $|\Delta m| \geq 0.20$. Error bars are 95% confidence intervals from 2,000 chromosome-cluster bootstrap resamples. Unlike Figure S6, which assesses conditional effect-size accuracy in a strict four-caller shared callable space, this analysis retains caller-specific coverage loss as part of the outcome.

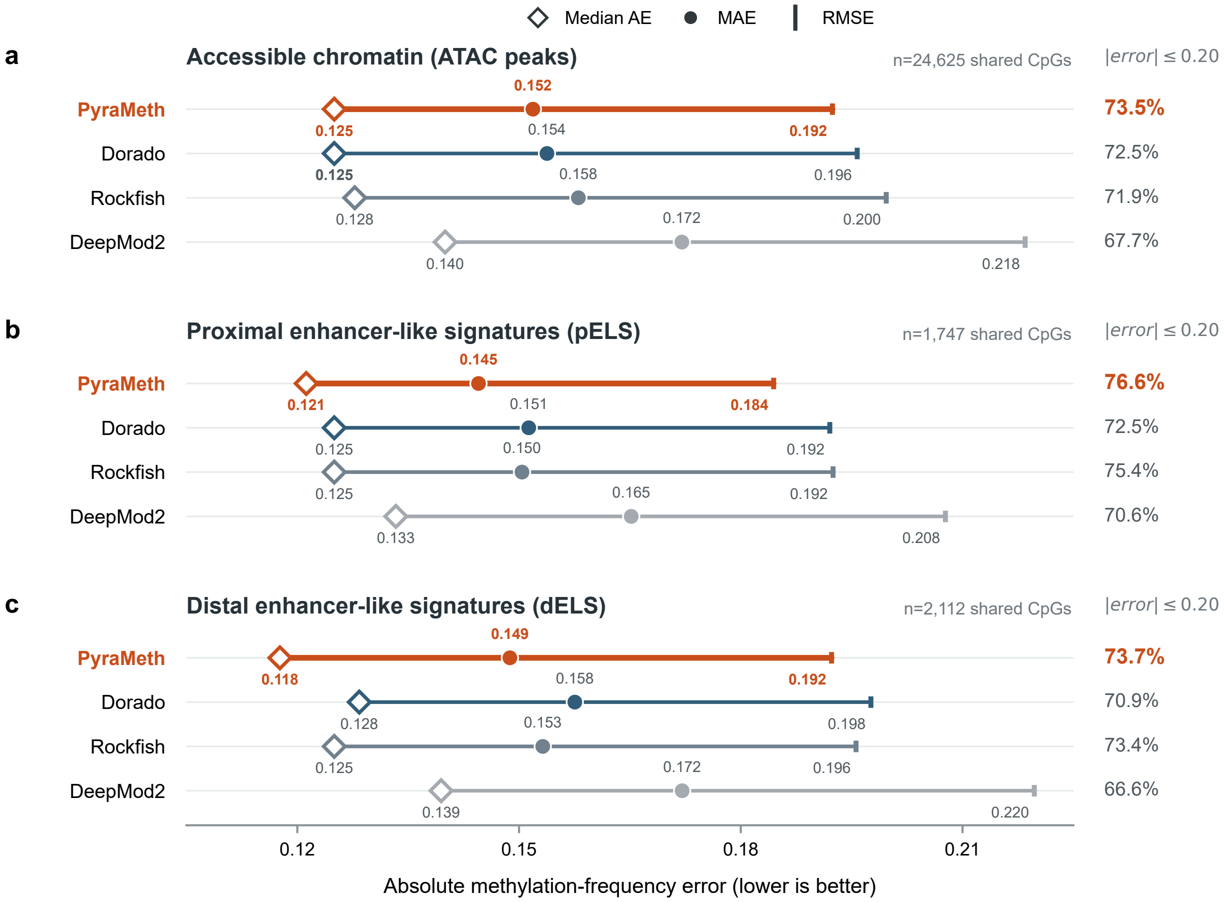


**Figure S8.** Methylation-frequency accuracy within accessible chromatin and enhancer-like cCREs (HG001/GM12878, chromosome 1). The four callers were evaluated against EM-seq at identical CpG sites in **a** GM12878 ATAC-seq peaks ($n = 24{,}625$), **b** proximal enhancer-like signatures (pELS; $n = 1{,}747$), and **c** distal enhancer-like signatures (dELS; $n = 2{,}112$). Diamonds, circles, and terminal ticks mark median absolute error (Median AE), mean absolute error (MAE), and root mean squared error (RMSE), respectively. These landmarks share an absolute-error axis restricted to 0.105–0.225 to resolve between-method differences; no bar length is encoded from the truncated origin. The right column reports the percentage of CpGs with $|\text{error}| \leq 0.20$. PyraMeth has the lowest MAE and RMSE and the largest fraction within the 0.20 tolerance in all three regulatory contexts; it also has the lowest Median AE in pELS and dELS and ties Dorado for the lowest Median AE in ATAC peaks.

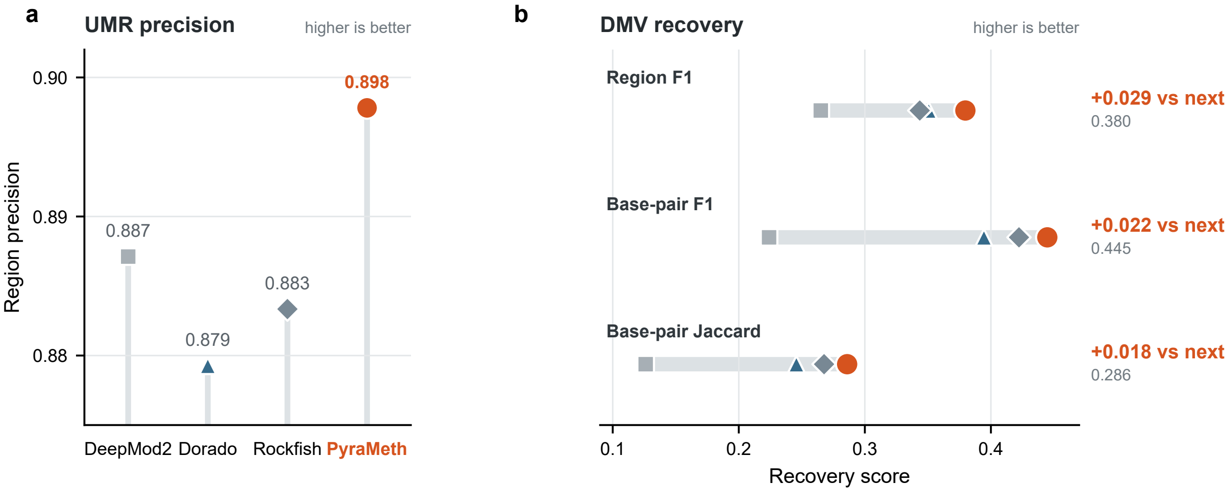


**Figure S9.** UMR precision and DNA methylation valley (DMV) recovery (HG001, chromosome 1). All four callers were restricted to the same 2,190,653 CpG sites, processed with identical MethyLasso settings using observed CpG coverage as the weight, and evaluated against EM-seq-derived regions. **a** Region-level precision for 3,242 reference unmethylated regions (UMRs). The precision axis is restricted to 0.875–0.902 to resolve between-method differences and does not encode magnitude from zero. **b** Region F1, base-pair F1, and base-pair Jaccard for 56 reference DMVs, reported as the UMR-DMV category by MethyLasso. Within each metric, all callers are shown on a common horizontal scale. Orange annotations give PyraMeth's absolute margin over the next-best caller; gray values give its corresponding absolute score. Results are descriptive for one subsampling replicate.

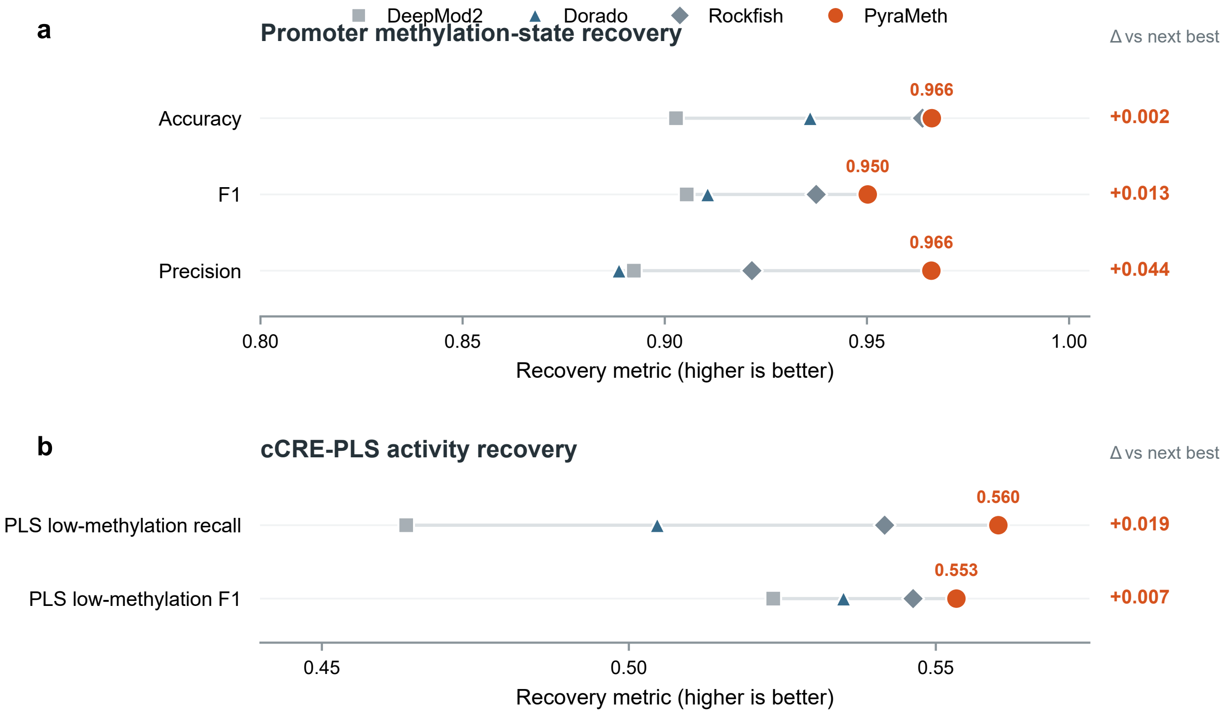



**Figure S10.** Promoter methylation-state and cCRE promoter-like signature (PLS) activity recovery (HG001/GM12878, chromosome 1). All four callers were evaluated on identical CpG sites against the EM-seq reference. **a** Methylation-state accuracy, macro-F1, and macro-precision among 1,296 PLS promoters containing at least five common CpGs. Low, intermediate, and high methylation were defined as promoter-average methylation below 0.2, from 0.2 to 0.6, and above 0.6, respectively. **b** Recall and F1 when low promoter methylation ($< 0.2$) was used as an operational marker of cCRE-PLS activity across all 5,425 eligible promoters. Orange labels show PyraMeth estimates; $\Delta$ denotes the absolute margin over the next-best caller. Values are descriptive point estimates and do not denote statistical significance.

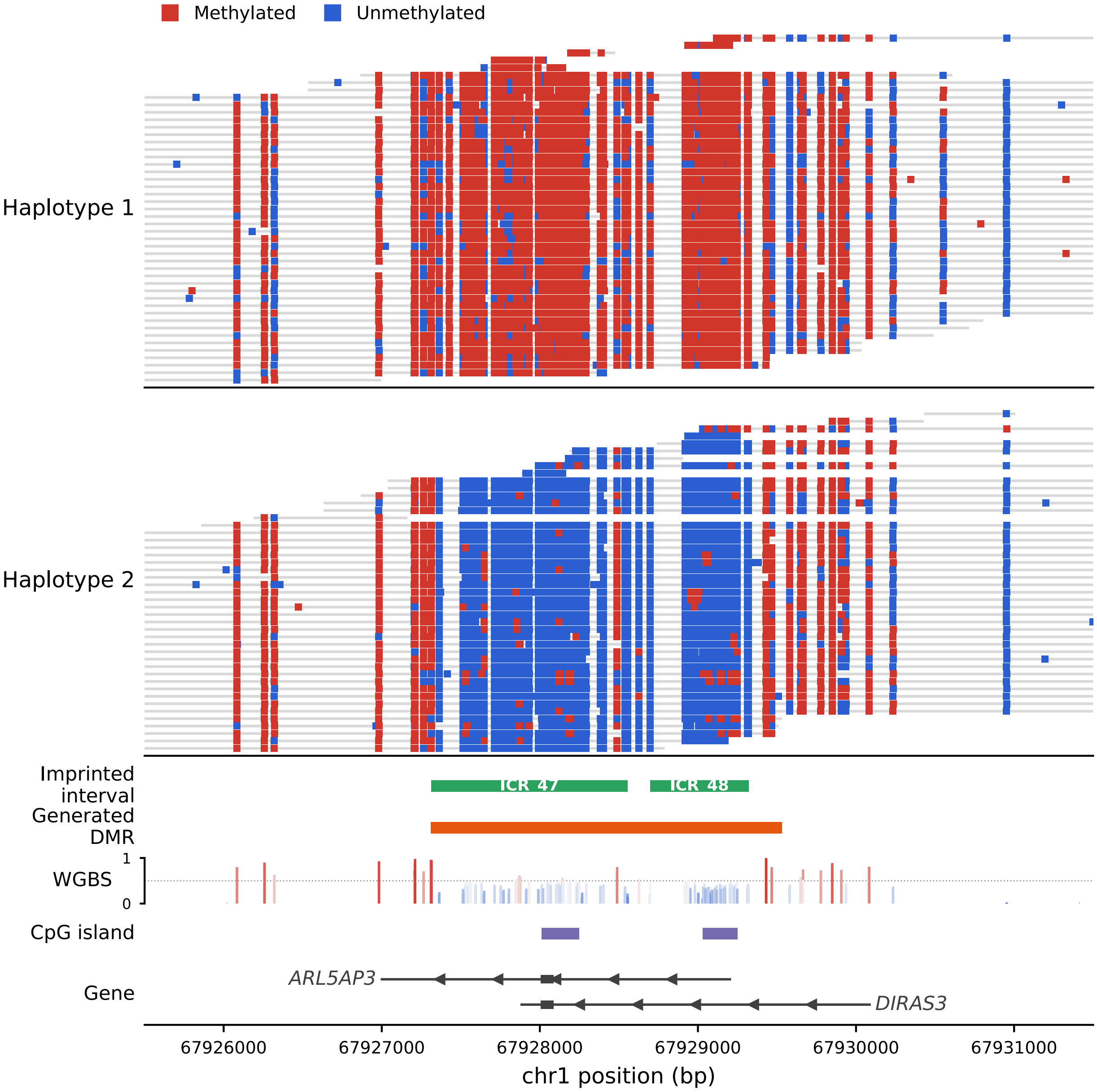


**Figure S11.** Haplotype-resolved CpG methylation at the imprinted *DIRAS3* locus (HG002, R10.4.1, 5 kHz; chromosome 1, CHM13v2 coordinates). Reads were phased into parental haplotypes with Clair3[2] and WhatsHap[3], and 5mC was called per read by PyraMeth. **Top two panels:** individual reads (one per row, gray backbone) with each CpG call colored red (methylated) or blue (unmethylated), shown separately for Haplotype 1 and Haplotype 2. One haplotype is densely methylated while the other is near-unmethylated across the promoter CpG island, the expected monoallelic signature of an imprinted control region. **Lower tracks:** the *DIRAS3* imprinted control sub-regions (ICR_47 and ICR_48) from the imprintome catalog[4]; the differentially methylated region called directly from the phased reads (DSS); bulk WGBS methylation (per-CpG fraction, ≈0.5 across the locus, as expected for monoallelic methylation in a diploid sample); the UCSC CpG island; and the gene model. The PyraMeth-derived DMR coincides with the annotated imprinted interval and with the WGBS signal.

### Supporting Tables

**Table S1.** Complete-depth site-level methylation frequency estimation for HG001 (R10.4.1 5 kHz). Mean ± SD over five subsampling replicates for Pearson ($r$), coefficient of determination ($r^2$), Spearman ($\rho$), and RMSE; **bold** marks the best value per depth and metric. *Full* denotes the complete sample depth with no subsampling, so no SD is reported.

| Coverage | Method | $r$ | $r^2$ | $\rho$ | RMSE |
|---|---|---|---|---|---|
| 5× | Dorado | 0.904 ± 0.0005 | 0.817 ± 0.0009 | 0.884 ± 0.0010 | 0.172 ± 0.0005 |
| | DeepMod2 | 0.868 ± 0.0013 | 0.754 ± 0.0023 | 0.855 ± 0.0014 | 0.198 ± 0.0007 |
| | Rockfish | 0.904 ± 0.0007 | 0.816 ± 0.0012 | 0.878 ± 0.0012 | 0.175 ± 0.0005 |
| | PyraMeth | **0.920 ± 0.0009** | **0.847 ± 0.0017** | **0.901 ± 0.0014** | **0.150 ± 0.0006** |
| 10× | Dorado | 0.912 ± 0.0002 | 0.832 ± 0.0003 | 0.892 ± 0.0003 | 0.165 ± 0.0002 |
| | DeepMod2 | 0.884 ± 0.0008 | 0.781 ± 0.0013 | 0.866 ± 0.0006 | 0.188 ± 0.0005 |
| | Rockfish | 0.912 ± 0.0003 | 0.832 ± 0.0005 | 0.889 ± 0.0003 | 0.167 ± 0.0002 |
| | PyraMeth | **0.932 ± 0.0003** | **0.868 ± 0.0006** | **0.913 ± 0.0002** | **0.142 ± 0.0002** |
| 20× | Dorado | 0.926 ± 0.0001 | 0.857 ± 0.0001 | 0.906 ± 0.0001 | 0.150 ± 0.0001 |
| | DeepMod2 | 0.897 ± 0.0002 | 0.805 ± 0.0003 | 0.880 ± 0.0001 | 0.176 ± 0.0001 |
| | Rockfish | 0.924 ± 0 | 0.854 ± 0.0001 | 0.902 ± 0.0001 | 0.154 ± 0 |
| | PyraMeth | **0.941 ± 0** | **0.886 ± 0.0001** | **0.925 ± 0.0001** | **0.133 ± 0.0001** |
| 30× | Dorado | 0.935 ± 0 | 0.875 ± 0.0001 | 0.916 ± 0 | 0.139 ± 0 |
| | DeepMod2 | 0.908 ± 0.0001 | 0.825 ± 0.0001 | 0.892 ± 0.0001 | 0.165 ± 0.0001 |
| | Rockfish | 0.932 ± 0 | 0.869 ± 0.0001 | 0.910 ± 0.0001 | 0.145 ± 0 |
| | PyraMeth | **0.944 ± 0.0001** | **0.892 ± 0.0001** | **0.929 ± 0.0001** | **0.130 ± 0.0001** |
| 40× | Dorado | 0.941 ± 0 | 0.885 ± 0.0001 | 0.921 ± 0.0001 | 0.132 ± 0 |
| | DeepMod2 | 0.915 ± 0.0001 | 0.838 ± 0.0001 | 0.899 ± 0 | 0.158 ± 0.0001 |
| | Rockfish | 0.937 ± 0 | 0.877 ± 0 | 0.914 ± 0 | 0.139 ± 0 |
| | PyraMeth | **0.946 ± 0** | **0.895 ± 0.0001** | **0.931 ± 0** | **0.128 ± 0.0001** |
| 50× | Dorado | 0.944 ± 0 | 0.891 ± 0 | 0.925 ± 0 | 0.128 ± 0 |
| | DeepMod2 | 0.920 ± 0 | 0.846 ± 0.0001 | 0.903 ± 0 | 0.153 ± 0 |
| | Rockfish | 0.939 ± 0 | 0.882 ± 0 | 0.916 ± 0.0001 | 0.136 ± 0 |
| | PyraMeth | **0.947 ± 0** | **0.897 ± 0.0001** | **0.932 ± 0** | **0.127 ± 0** |
| 60× | Dorado | 0.946 ± 0 | 0.896 ± 0 | 0.927 ± 0 | **0.125 ± 0** |
| | DeepMod2 | 0.922 ± 0 | 0.851 ± 0 | 0.906 ± 0 | 0.150 ± 0 |
| | Rockfish | 0.941 ± 0 | 0.886 ± 0 | 0.918 ± 0 | 0.134 ± 0 |
| | PyraMeth | **0.948 ± 0** | **0.899 ± 0** | **0.933 ± 0** | 0.126 ± 0 |
| 70× | Dorado | 0.948 ± 0 | 0.899 ± 0 | 0.929 ± 0 | **0.123 ± 0** |
| | DeepMod2 | 0.924 ± 0 | 0.854 ± 0 | 0.908 ± 0 | 0.148 ± 0 |
| | Rockfish | 0.942 ± 0 | 0.888 ± 0 | 0.919 ± 0 | 0.132 ± 0 |
| | PyraMeth | **0.949 ± 0** | **0.900 ± 0** | **0.934 ± 0** | 0.125 ± 0 |
| Full (72.7×) | Dorado | 0.948 | 0.899 | 0.929 | **0.123** |
| | DeepMod2 | 0.925 | 0.855 | 0.909 | 0.148 |
| | Rockfish | 0.943 | 0.889 | 0.919 | 0.132 |
| | PyraMeth | **0.949** | **0.900** | **0.934** | 0.125 |

**Table S2.** Complete-depth site-level methylation frequency estimation for HG002 (R10.4.1 5 kHz). Mean ± SD over five subsampling replicates for Pearson ($r$), coefficient of determination ($r^2$), Spearman ($\rho$), and RMSE; **bold** marks the best value per depth and metric. *Full* denotes the complete sample depth with no subsampling, so no SD is reported.

| Coverage | Method | $r$ | $r^2$ | $\rho$ | RMSE |
|---|---|---|---|---|---|
| 5× | Dorado | 0.914 ± 0.0014 | 0.835 ± 0.0026 | 0.824 ± 0.0019 | 0.151 ± 0.0004 |
| | DeepMod2 | 0.875 ± 0.0039 | 0.766 ± 0.0069 | 0.799 ± 0.0049 | 0.181 ± 0.0015 |
| | Rockfish | 0.918 ± 0.0016 | 0.843 ± 0.0029 | 0.828 ± 0.0021 | 0.153 ± 0.0005 |
| | PyraMeth | **0.937 ± 0.0015** | **0.879 ± 0.0028** | **0.865 ± 0.0019** | **0.122 ± 0.0006** |
| 10× | Dorado | 0.925 ± 0.0003 | 0.855 ± 0.0005 | 0.843 ± 0.0007 | 0.144 ± 0.0002 |
| | DeepMod2 | 0.896 ± 0.0005 | 0.803 ± 0.0009 | 0.822 ± 0.0010 | 0.169 ± 0.0003 |
| | Rockfish | 0.928 ± 0.0003 | 0.861 ± 0.0006 | 0.848 ± 0.0006 | 0.146 ± 0.0003 |
| | PyraMeth | **0.950 ± 0.0001** | **0.903 ± 0.0002** | **0.885 ± 0.0004** | **0.111 ± 0** |
| 20× | Dorado | 0.940 ± 0.0001 | 0.883 ± 0.0001 | 0.865 ± 0.0003 | 0.130 ± 0.0001 |
| | DeepMod2 | 0.911 ± 0.0003 | 0.830 ± 0.0005 | 0.842 ± 0.0002 | 0.157 ± 0.0002 |
| | Rockfish | 0.940 ± 0.0001 | 0.884 ± 0.0001 | 0.867 ± 0.0001 | 0.134 ± 0.0001 |
| | PyraMeth | **0.961 ± 0.0001** | **0.924 ± 0.0002** | **0.903 ± 0.0002** | **0.099 ± 0.0001** |
| 30× | Dorado | 0.950 ± 0.0001 | 0.902 ± 0.0001 | 0.878 ± 0.0002 | 0.119 ± 0.0001 |
| | DeepMod2 | 0.920 ± 0.0001 | 0.846 ± 0.0003 | 0.855 ± 0.0003 | 0.149 ± 0.0001 |
| | Rockfish | 0.948 ± 0 | 0.899 ± 0 | 0.877 ± 0.0001 | 0.125 ± 0 |
| | PyraMeth | **0.965 ± 0** | **0.932 ± 0.0001** | **0.909 ± 0.0002** | **0.094 ± 0** |
| 40× | Dorado | 0.955 ± 0.0001 | 0.913 ± 0.0001 | 0.887 ± 0.0002 | 0.112 ± 0.0001 |
| | DeepMod2 | 0.925 ± 0.0002 | 0.856 ± 0.0003 | 0.862 ± 0.0002 | 0.143 ± 0.0001 |
| | Rockfish | 0.952 ± 0.0001 | 0.907 ± 0.0002 | 0.882 ± 0.0002 | 0.120 ± 0.0001 |
| | PyraMeth | **0.967 ± 0** | **0.936 ± 0.0001** | **0.912 ± 0.0001** | **0.091 ± 0** |
| 50× | Dorado | 0.959 ± 0 | 0.919 ± 0 | 0.892 ± 0.0001 | 0.108 ± 0 |
| | DeepMod2 | 0.928 ± 0.0001 | 0.862 ± 0.0002 | 0.867 ± 0.0002 | 0.139 ± 0.0001 |
| | Rockfish | 0.955 ± 0 | 0.912 ± 0.0001 | 0.885 ± 0.0001 | 0.117 ± 0.0001 |
| | PyraMeth | **0.968 ± 0** | **0.938 ± 0.0001** | **0.913 ± 0.0001** | **0.090 ± 0** |
| 60× | Dorado | 0.961 ± 0 | 0.924 ± 0.0001 | 0.896 ± 0.0001 | 0.105 ± 0 |
| | DeepMod2 | 0.930 ± 0.0001 | 0.866 ± 0.0001 | 0.870 ± 0.0001 | 0.137 ± 0 |
| | Rockfish | 0.957 ± 0 | 0.915 ± 0 | 0.887 ± 0 | 0.115 ± 0 |
| | PyraMeth | **0.969 ± 0** | **0.939 ± 0** | **0.914 ± 0** | **0.089 ± 0** |
| 70× | Dorado | 0.963 ± 0 | 0.927 ± 0 | 0.899 ± 0 | 0.103 ± 0 |
| | DeepMod2 | 0.932 ± 0 | 0.868 ± 0.0001 | 0.873 ± 0 | 0.135 ± 0 |
| | Rockfish | 0.958 ± 0 | 0.917 ± 0 | 0.888 ± 0 | 0.114 ± 0 |
| | PyraMeth | **0.969 ± 0** | **0.940 ± 0** | **0.915 ± 0** | **0.088 ± 0** |
| 80× | Dorado | 0.964 ± 0 | 0.930 ± 0 | 0.902 ± 0 | 0.101 ± 0 |
| | DeepMod2 | 0.933 ± 0 | 0.870 ± 0 | 0.875 ± 0 | 0.134 ± 0 |
| | Rockfish | 0.959 ± 0 | 0.919 ± 0 | 0.889 ± 0 | 0.113 ± 0 |
| | PyraMeth | **0.970 ± 0** | **0.940 ± 0** | **0.915 ± 0** | **0.088 ± 0** |
| Full (84.4×) | Dorado | 0.965 | 0.930 | 0.903 | 0.101 |
| | DeepMod2 | 0.933 | 0.871 | 0.876 | 0.134 |
| | Rockfish | 0.959 | 0.920 | 0.890 | 0.112 |
| | PyraMeth | **0.970** | **0.941** | **0.915** | **0.087** |

**Table S3.** Complete-depth site-level methylation frequency estimation for HG003 (R10.4.1 5 kHz). Mean ± SD over five subsampling replicates for Pearson ($r$), coefficient of determination ($r^2$), Spearman ($\rho$), and RMSE; **bold** marks the best value per depth and metric. *Full* denotes the complete sample depth with no subsampling, so no SD is reported.

| Coverage | Method | $r$ | $r^2$ | $\rho$ | RMSE |
|---|---|---|---|---|---|
| 5× | Dorado | 0.895 ± 0.0004 | 0.801 ± 0.0007 | 0.855 ± 0.0014 | 0.167 ± 0.0002 |
| | DeepMod2 | 0.861 ± 0.0014 | 0.741 ± 0.0025 | 0.830 ± 0.0025 | 0.192 ± 0.0005 |
| | Rockfish | 0.899 ± 0.0005 | 0.807 ± 0.0009 | 0.852 ± 0.0014 | 0.169 ± 0.0003 |
| | PyraMeth | **0.917 ± 0.0004** | **0.840 ± 0.0007** | **0.880 ± 0.0016** | **0.142 ± 0.0002** |
| 10× | Dorado | 0.906 ± 0.0002 | 0.821 ± 0.0004 | 0.868 ± 0.0004 | 0.159 ± 0.0001 |
| | DeepMod2 | 0.881 ± 0.0005 | 0.776 ± 0.0010 | 0.847 ± 0.0007 | 0.180 ± 0.0003 |
| | Rockfish | 0.909 ± 0.0002 | 0.826 ± 0.0003 | 0.867 ± 0.0004 | 0.160 ± 0.0001 |
| | PyraMeth | **0.931 ± 0.0003** | **0.867 ± 0.0005** | **0.897 ± 0.0006** | **0.132 ± 0.0001** |
| 20× | Dorado | 0.924 ± 0.0001 | 0.855 ± 0.0002 | 0.889 ± 0.0001 | 0.141 ± 0.0001 |
| | DeepMod2 | 0.898 ± 0.0003 | 0.806 ± 0.0005 | 0.865 ± 0.0002 | 0.167 ± 0.0002 |
| | Rockfish | 0.925 ± 0.0001 | 0.855 ± 0.0001 | 0.885 ± 0.0001 | 0.145 ± 0.0001 |
| | PyraMeth | **0.944 ± 0.0001** | **0.890 ± 0.0001** | **0.914 ± 0.0002** | **0.121 ± 0.0001** |
| 30× | Dorado | 0.936 ± 0.0001 | 0.876 ± 0.0001 | 0.902 ± 0.0001 | 0.129 ± 0.0001 |
| | DeepMod2 | 0.911 ± 0.0001 | 0.829 ± 0.0002 | 0.879 ± 0.0001 | 0.154 ± 0.0001 |
| | Rockfish | 0.935 ± 0.0001 | 0.874 ± 0.0001 | 0.895 ± 0.0001 | 0.134 ± 0.0001 |
| | PyraMeth | **0.948 ± 0** | **0.899 ± 0** | **0.920 ± 0** | **0.116 ± 0** |
| 40× | Dorado | 0.943 ± 0 | 0.889 ± 0.0001 | 0.909 ± 0.0001 | 0.121 ± 0 |
| | DeepMod2 | 0.919 ± 0 | 0.845 ± 0.0001 | 0.889 ± 0.0001 | 0.146 ± 0 |
| | Rockfish | 0.940 ± 0.0001 | 0.884 ± 0.0001 | 0.901 ± 0.0001 | 0.127 ± 0.0001 |
| | PyraMeth | **0.950 ± 0** | **0.903 ± 0** | **0.923 ± 0.0001** | **0.114 ± 0** |
| 50× | Dorado | 0.947 ± 0 | 0.897 ± 0 | 0.915 ± 0 | 0.116 ± 0 |
| | DeepMod2 | 0.925 ± 0 | 0.855 ± 0.0001 | 0.895 ± 0.0001 | 0.141 ± 0 |
| | Rockfish | 0.944 ± 0 | 0.891 ± 0.0001 | 0.904 ± 0.0001 | 0.123 ± 0 |
| | PyraMeth | **0.952 ± 0** | **0.906 ± 0** | **0.924 ± 0** | **0.112 ± 0** |
| 60× | Dorado | 0.950 ± 0 | 0.903 ± 0 | 0.918 ± 0 | 0.113 ± 0 |
| | DeepMod2 | 0.928 ± 0 | 0.861 ± 0 | 0.899 ± 0 | 0.137 ± 0 |
| | Rockfish | 0.946 ± 0 | 0.896 ± 0 | 0.907 ± 0 | 0.121 ± 0 |
| | PyraMeth | **0.953 ± 0** | **0.908 ± 0** | **0.926 ± 0** | **0.111 ± 0** |
| Full (67.8×) | Dorado | 0.952 | 0.906 | 0.920 | 0.111 |
| | DeepMod2 | 0.930 | 0.865 | 0.901 | 0.135 |
| | Rockfish | 0.948 | 0.898 | 0.908 | 0.119 |
| | PyraMeth | **0.954** | **0.910** | **0.926** | **0.110** |

**Table S4.** Complete-depth site-level methylation frequency estimation for HG004 (R10.4.1 5 kHz). Mean ± SD over five subsampling replicates for Pearson ($r$), coefficient of determination ($r^2$), Spearman ($\rho$), and RMSE; **bold** marks the best value per depth and metric. *Full* denotes the complete sample depth with no subsampling, so no SD is reported.

| Coverage | Method | $r$ | $r^2$ | $\rho$ | RMSE |
| --- | --- | --- | --- | --- | --- |
| 5× | Dorado | 0.882 ± 0.0017 | 0.778 ± 0.0030 | 0.800 ± 0.0025 | 0.169 ± 0.0007 |
| | DeepMod2 | 0.825 ± 0.0030 | 0.680 ± 0.0049 | 0.765 ± 0.0030 | 0.202 ± 0.0011 |
| | Rockfish | 0.885 ± 0.0016 | 0.784 ± 0.0028 | 0.798 ± 0.0025 | 0.173 ± 0.0007 |
| | PyraMeth | **0.910 ± 0.0013** | **0.827 ± 0.0024** | **0.839 ± 0.0023** | **0.139 ± 0.0005** |
| 10× | Dorado | 0.895 ± 0.0005 | 0.801 ± 0.0008 | 0.827 ± 0.0003 | 0.164 ± 0.0003 |
| | DeepMod2 | 0.870 ± 0.0005 | 0.757 ± 0.0009 | 0.813 ± 0.0004 | 0.182 ± 0.0003 |
| | Rockfish | 0.899 ± 0.0005 | 0.808 ± 0.0008 | 0.829 ± 0.0002 | 0.165 ± 0.0003 |
| | PyraMeth | **0.923 ± 0.0005** | **0.852 ± 0.0009** | **0.867 ± 0.0005** | **0.133 ± 0.0003** |
| 20× | Dorado | 0.911 ± 0.0001 | 0.829 ± 0.0002 | 0.849 ± 0.0002 | 0.151 ± 0.0001 |
| | DeepMod2 | 0.890 ± 0.0002 | 0.792 ± 0.0004 | 0.834 ± 0.0004 | 0.169 ± 0.0001 |
| | Rockfish | 0.913 ± 0.0001 | 0.833 ± 0.0002 | 0.849 ± 0.0003 | 0.153 ± 0.0001 |
| | PyraMeth | **0.934 ± 0.0001** | **0.872 ± 0.0002** | **0.885 ± 0.0002** | **0.125 ± 0.0001** |
| 30× | Dorado | 0.921 ± 0.0001 | 0.848 ± 0.0001 | 0.863 ± 0.0001 | 0.141 ± 0.0001 |
| | DeepMod2 | 0.902 ± 0.0001 | 0.814 ± 0.0001 | 0.849 ± 0.0001 | 0.158 ± 0.0001 |
| | Rockfish | 0.921 ± 0 | 0.849 ± 0.0001 | 0.861 ± 0.0001 | 0.145 ± 0.0001 |
| | PyraMeth | **0.938 ± 0.0001** | **0.879 ± 0.0001** | **0.892 ± 0.0001** | **0.122 ± 0** |
| 40× | Dorado | 0.927 ± 0.0001 | 0.860 ± 0.0001 | 0.872 ± 0.0001 | 0.135 ± 0 |
| | DeepMod2 | 0.911 ± 0.0001 | 0.829 ± 0.0001 | 0.859 ± 0.0001 | 0.150 ± 0.0001 |
| | Rockfish | 0.927 ± 0 | 0.859 ± 0.0001 | 0.868 ± 0.0001 | 0.139 ± 0 |
| | PyraMeth | **0.940 ± 0** | **0.883 ± 0** | **0.895 ± 0** | **0.120 ± 0** |
| 50× | Dorado | 0.932 ± 0 | 0.868 ± 0 | 0.878 ± 0.0001 | 0.130 ± 0 |
| | DeepMod2 | 0.916 ± 0 | 0.839 ± 0.0001 | 0.866 ± 0.0001 | 0.145 ± 0 |
| | Rockfish | 0.930 ± 0 | 0.866 ± 0 | 0.872 ± 0.0001 | 0.135 ± 0 |
| | PyraMeth | **0.941 ± 0** | **0.885 ± 0** | **0.897 ± 0** | **0.118 ± 0** |
| Full (59.5×) | Dorado | 0.934 | 0.873 | 0.883 | 0.128 |
| | DeepMod2 | 0.919 | 0.845 | 0.870 | 0.142 |
| | Rockfish | 0.933 | 0.870 | 0.876 | 0.133 |
| | PyraMeth | **0.942** | **0.887** | **0.898** | **0.117** |

**Table S5.** Complete-depth site-level methylation frequency estimation for HG002 (R10.4.1 4 kHz). Mean ± SD over five subsampling replicates for Pearson ($r$), coefficient of determination ($r^2$), Spearman ($\rho$), and RMSE; **bold** marks the best value per depth and metric. *Full* denotes the complete sample depth with no subsampling, so no SD is reported.

| Coverage | Method | $r$ | $r^2$ | $\rho$ | RMSE |
|---|---|---|---|---|---|
| | Dorado | 0.911 ± 0.0009 | 0.829 ± 0.0017 | 0.830 ± 0.0004 | 0.151 ± 0.0007 |
| 5× | DeepMod2 | 0.834 ± 0.0028 | 0.695 ± 0.0046 | 0.797 ± 0.0017 | 0.217 ± 0.0021 |
| | PyraMeth | **0.931 ± 0.0005** | **0.867 ± 0.0010** | **0.861 ± 0.0007** | **0.125 ± 0.0004** |
| | Dorado | 0.927 ± 0.0004 | 0.859 ± 0.0007 | 0.856 ± 0.0004 | 0.140 ± 0.0003 |
| 10× | DeepMod2 | 0.887 ± 0.0008 | 0.786 ± 0.0014 | 0.838 ± 0.0006 | 0.178 ± 0.0007 |
| | PyraMeth | **0.951 ± 0.0003** | **0.904 ± 0.0005** | **0.891 ± 0.0004** | **0.109 ± 0.0002** |
| | Dorado | 0.943 ± 0.0001 | 0.890 ± 0.0001 | 0.879 ± 0.0002 | 0.122 ± 0.0001 |
| 20× | DeepMod2 | 0.905 ± 0.0004 | 0.818 ± 0.0007 | 0.857 ± 0.0003 | 0.162 ± 0.0004 |
| | PyraMeth | **0.963 ± 0.0001** | **0.928 ± 0.0001** | **0.909 ± 0.0001** | **0.096 ± 0.0001** |
| | Dorado | 0.954 ± 0 | 0.910 ± 0.0001 | 0.892 ± 0.0001 | 0.110 ± 0 |
| 30× | DeepMod2 | 0.909 ± 0.0003 | 0.826 ± 0.0005 | 0.866 ± 0.0003 | 0.157 ± 0.0003 |
| | PyraMeth | **0.967 ± 0** | **0.935 ± 0** | **0.914 ± 0.0001** | **0.091 ± 0** |
| | Dorado | 0.960 ± 0 | 0.921 ± 0.0001 | 0.900 ± 0.0001 | 0.102 ± 0 |
| 40× | DeepMod2 | 0.911 ± 0.0003 | 0.829 ± 0.0005 | 0.870 ± 0.0002 | 0.155 ± 0.0003 |
| | PyraMeth | **0.969 ± 0.0001** | **0.938 ± 0.0001** | **0.916 ± 0.0001** | **0.089 ± 0.0001** |
| | Dorado | 0.963 ± 0 | 0.928 ± 0.0001 | 0.905 ± 0.0001 | 0.097 ± 0 |
| 50× | DeepMod2 | 0.911 ± 0.0002 | 0.831 ± 0.0003 | 0.873 ± 0.0002 | 0.154 ± 0.0002 |
| | PyraMeth | **0.970 ± 0** | **0.940 ± 0.0001** | **0.917 ± 0.0001** | **0.088 ± 0** |
| | Dorado | 0.966 ± 0 | 0.932 ± 0 | 0.909 ± 0 | 0.094 ± 0 |
| 60× | DeepMod2 | 0.912 ± 0.0001 | 0.831 ± 0.0001 | 0.875 ± 0.0001 | 0.154 ± 0 |
| | PyraMeth | **0.970 ± 0** | **0.941 ± 0** | **0.918 ± 0** | **0.087 ± 0** |
| | Dorado | 0.967 | 0.934 | 0.911 | 0.092 |
| Full (65.3×) | DeepMod2 | 0.912 | 0.831 | 0.875 | 0.154 |
| | PyraMeth | **0.970** | **0.942** | **0.918** | **0.087** |

**Table S6.** Complete-depth site-level methylation frequency estimation for HG003 (R10.4.1 4 kHz). Mean ± SD over five subsampling replicates for Pearson ($r$), coefficient of determination ($r^2$), Spearman ($\rho$), and RMSE; **bold** marks the best value per depth and metric. *Full* denotes the complete sample depth with no subsampling, so no SD is reported.

| Coverage | Method | $r$ | $r^2$ | $\rho$ | RMSE |
|---|---|---|---|---|---|
| | Dorado | 0.900 ± 0.0006 | 0.811 ± 0.0011 | 0.857 ± 0.0009 | 0.164 ± 0.0003 |
| 5× | DeepMod2 | 0.875 ± 0.0012 | 0.766 ± 0.0021 | 0.850 ± 0.0011 | 0.187 ± 0.0007 |
| | PyraMeth | **0.921 ± 0.0007** | **0.849 ± 0.0013** | **0.882 ± 0.0012** | **0.137 ± 0.0003** |
| | Dorado | 0.910 ± 0.0004 | 0.828 ± 0.0006 | 0.870 ± 0.0003 | 0.157 ± 0.0002 |
| 10× | DeepMod2 | 0.898 ± 0.0005 | 0.806 ± 0.0008 | 0.868 ± 0.0004 | 0.169 ± 0.0003 |
| | PyraMeth | **0.937 ± 0.0002** | **0.878 ± 0.0003** | **0.902 ± 0.0002** | **0.125 ± 0.0001** |
| | Dorado | 0.926 ± 0.0001 | 0.857 ± 0.0002 | 0.890 ± 0.0002 | 0.141 ± 0.0001 |
| 20× | DeepMod2 | 0.916 ± 0.0002 | 0.839 ± 0.0003 | 0.886 ± 0.0002 | 0.151 ± 0.0001 |
| | PyraMeth | **0.949 ± 0** | **0.900 ± 0.0001** | **0.918 ± 0.0001** | **0.113 ± 0** |
| | Dorado | 0.937 ± 0 | 0.879 ± 0.0001 | 0.903 ± 0.0001 | 0.128 ± 0 |
| 30× | DeepMod2 | 0.926 ± 0.0001 | 0.858 ± 0.0001 | 0.898 ± 0.0001 | 0.140 ± 0.0001 |
| | PyraMeth | **0.953 ± 0** | **0.908 ± 0.0001** | **0.924 ± 0** | **0.109 ± 0** |
| | Dorado | 0.944 ± 0 | 0.892 ± 0 | 0.911 ± 0.0001 | 0.121 ± 0 |
| 40× | DeepMod2 | 0.932 ± 0.0001 | 0.868 ± 0.0001 | 0.905 ± 0.0001 | 0.134 ± 0.0001 |
| | PyraMeth | **0.955 ± 0** | **0.912 ± 0.0001** | **0.926 ± 0** | **0.107 ± 0** |
| | Dorado | 0.949 ± 0 | 0.900 ± 0.0001 | 0.916 ± 0 | 0.115 ± 0 |
| 50× | DeepMod2 | 0.935 ± 0.0001 | 0.873 ± 0.0001 | 0.909 ± 0.0001 | 0.131 ± 0.0001 |
| | PyraMeth | **0.957 ± 0** | **0.915 ± 0** | **0.928 ± 0** | **0.105 ± 0** |
| | Dorado | 0.951 ± 0 | 0.905 ± 0 | 0.920 ± 0 | 0.112 ± 0 |
| 60× | DeepMod2 | 0.936 ± 0.0001 | 0.877 ± 0.0001 | 0.911 ± 0.0001 | 0.129 ± 0.0001 |
| | PyraMeth | **0.958 ± 0** | **0.917 ± 0** | **0.929 ± 0** | **0.104 ± 0** |
| | Dorado | 0.954 ± 0 | 0.909 ± 0 | 0.923 ± 0 | 0.109 ± 0 |
| 70× | DeepMod2 | 0.937 ± 0 | 0.879 ± 0.0001 | 0.913 ± 0 | 0.128 ± 0 |
| | PyraMeth | **0.958 ± 0** | **0.919 ± 0** | **0.930 ± 0** | **0.103 ± 0** |
| | Dorado | 0.954 | 0.911 | 0.924 | 0.108 |
| Full (75.2×) | DeepMod2 | 0.938 | 0.880 | 0.914 | 0.127 |
| | PyraMeth | **0.959** | **0.919** | **0.930** | **0.103** |

**Table S7.** Complete-depth site-level methylation frequency estimation for HG004 (R10.4.1 4 kHz). Mean ± SD over five subsampling replicates for Pearson ($r$), coefficient of determination ($r^2$), Spearman ($\rho$), and RMSE; **bold** marks the best value per depth and metric. *Full* denotes the complete sample depth with no subsampling, so no SD is reported.

| Coverage | Method | $r$ | $r^2$ | $\rho$ | RMSE |
| --- | --- | --- | --- | --- | --- |
| | Dorado | 0.895 ± 0.0014 | 0.801 ± 0.0025 | 0.822 ± 0.0014 | 0.166 ± 0.0008 |
| 5× | DeepMod2 | 0.873 ± 0.0023 | 0.762 ± 0.0039 | 0.824 ± 0.0016 | 0.186 ± 0.0014 |
| | PyraMeth | **0.918 ± 0.0011** | **0.842 ± 0.0020** | **0.854 ± 0.0011** | **0.136 ± 0.0006** |
| | Dorado | 0.902 ± 0.0005 | 0.813 ± 0.0009 | 0.835 ± 0.0005 | 0.160 ± 0.0002 |
| 10× | DeepMod2 | 0.891 ± 0.0008 | 0.794 ± 0.0014 | 0.839 ± 0.0004 | 0.171 ± 0.0006 |
| | PyraMeth | **0.929 ± 0.0003** | **0.864 ± 0.0006** | **0.873 ± 0.0005** | **0.127 ± 0.0002** |
| | Dorado | 0.916 ± 0.0001 | 0.838 ± 0.0001 | 0.856 ± 0.0002 | 0.148 ± 0.0001 |
| 20× | DeepMod2 | 0.906 ± 0.0002 | 0.821 ± 0.0004 | 0.857 ± 0.0003 | 0.157 ± 0.0002 |
| | PyraMeth | **0.938 ± 0.0001** | **0.880 ± 0.0001** | **0.890 ± 0.0001** | **0.120 ± 0.0001** |
| | Dorado | 0.925 ± 0.0001 | 0.856 ± 0.0001 | 0.870 ± 0.0001 | 0.138 ± 0.0001 |
| 30× | DeepMod2 | 0.915 ± 0 | 0.837 ± 0.0001 | 0.870 ± 0.0001 | 0.149 ± 0.0001 |
| | PyraMeth | **0.941 ± 0.0001** | **0.885 ± 0.0001** | **0.895 ± 0** | **0.118 ± 0.0001** |
| | Dorado | 0.931 ± 0 | 0.867 ± 0.0001 | 0.878 ± 0.0001 | 0.132 ± 0 |
| 40× | DeepMod2 | 0.919 ± 0.0001 | 0.845 ± 0.0001 | 0.877 ± 0.0001 | 0.144 ± 0.0001 |
| | PyraMeth | **0.943 ± 0** | **0.888 ± 0** | **0.897 ± 0** | **0.116 ± 0** |
| | Dorado | 0.935 ± 0 | 0.874 ± 0.0001 | 0.884 ± 0.0001 | 0.128 ± 0 |
| 50× | DeepMod2 | 0.922 ± 0.0001 | 0.850 ± 0.0001 | 0.882 ± 0.0001 | 0.141 ± 0.0001 |
| | PyraMeth | **0.944 ± 0** | **0.891 ± 0** | **0.899 ± 0** | **0.115 ± 0** |
| | Dorado | 0.937 | 0.879 | 0.889 | 0.126 |
| Full (60.1×) | DeepMod2 | 0.924 | 0.853 | 0.885 | 0.139 |
| | PyraMeth | **0.945** | **0.892** | **0.900** | **0.114** |

**Table S8.** Complete-depth site-level methylation frequency estimation for *Mus musculus* C57BL/6 (R10.4.1 5 kHz, zero-shot transfer). Mean ± SD over five subsampling replicates for Pearson ($r$), coefficient of determination ($r^2$), Spearman ($\rho$), and RMSE; **bold** marks the best value per depth and metric. *Full* denotes the complete sample depth with no subsampling, so no SD is reported.

| Coverage | Method | $r$ | $r^2$ | $\rho$ | RMSE |
|---|---|---|---|---|---|
| 5× | Dorado | 0.568 ± 0.0074 | 0.323 ± 0.0084 | 0.487 ± 0.0057 | 0.232 ± 0.0014 |
| | DeepMod2 | 0.571 ± 0.0069 | 0.326 ± 0.0079 | 0.499 ± 0.0051 | 0.235 ± 0.0008 |
| | Rockfish | 0.577 ± 0.0068 | 0.333 ± 0.0079 | 0.491 ± 0.0054 | 0.227 ± 0.0011 |
| | PyraMeth | **0.621 ± 0.0075** | **0.385 ± 0.0092** | **0.537 ± 0.0042** | **0.209 ± 0.0009** |
| 10× | Dorado | 0.588 ± 0.0006 | 0.346 ± 0.0007 | 0.500 ± 0.0012 | 0.225 ± 0.0003 |
| | DeepMod2 | 0.576 ± 0.0011 | 0.332 ± 0.0012 | 0.500 ± 0.0009 | 0.230 ± 0.0002 |
| | Rockfish | 0.599 ± 0.0013 | 0.359 ± 0.0016 | 0.507 ± 0.0013 | 0.221 ± 0.0004 |
| | PyraMeth | **0.668 ± 0.0013** | **0.446 ± 0.0017** | **0.576 ± 0.0011** | **0.200 ± 0.0002** |
| 20× | Dorado | 0.687 ± 0.0010 | 0.472 ± 0.0013 | 0.582 ± 0.0012 | 0.202 ± 0.0002 |
| | DeepMod2 | 0.661 ± 0.0012 | 0.437 ± 0.0015 | 0.570 ± 0.0012 | 0.209 ± 0.0001 |
| | Rockfish | 0.693 ± 0.0012 | 0.481 ± 0.0016 | 0.586 ± 0.0013 | 0.199 ± 0.0003 |
| | PyraMeth | **0.774 ± 0.0008** | **0.600 ± 0.0012** | **0.673 ± 0.0008** | **0.184 ± 0.0002** |
| 30× | Dorado | 0.764 ± 0.0008 | 0.584 ± 0.0012 | 0.650 ± 0.0010 | 0.181 ± 0.0002 |
| | DeepMod2 | 0.730 ± 0.0005 | 0.533 ± 0.0007 | 0.631 ± 0.0008 | 0.190 ± 0.0001 |
| | Rockfish | 0.769 ± 0.0006 | 0.591 ± 0.0009 | 0.653 ± 0.0008 | 0.178 ± 0.0002 |
| | PyraMeth | **0.832 ± 0.0003** | **0.692 ± 0.0006** | **0.730 ± 0.0006** | **0.175 ± 0.0001** |
| 40× | Dorado | 0.810 ± 0.0004 | 0.656 ± 0.0006 | 0.694 ± 0.0004 | 0.167 ± 0.0002 |
| | DeepMod2 | 0.772 ± 0.0004 | 0.596 ± 0.0006 | 0.670 ± 0.0005 | 0.178 ± 0.0001 |
| | Rockfish | 0.813 ± 0.0003 | 0.662 ± 0.0005 | 0.696 ± 0.0004 | **0.164 ± 0.0001** |
| | PyraMeth | **0.861 ± 0.0002** | **0.742 ± 0.0004** | **0.763 ± 0.0002** | 0.170 ± 0.0001 |
| 50× | Dorado | 0.836 ± 0.0001 | 0.699 ± 0.0002 | 0.722 ± 0.0002 | 0.158 ± 0 |
| | DeepMod2 | 0.796 ± 0.0002 | 0.633 ± 0.0003 | 0.694 ± 0.0002 | 0.170 ± 0 |
| | Rockfish | 0.840 ± 0.0001 | 0.705 ± 0.0002 | 0.724 ± 0.0002 | **0.155 ± 0** |
| | PyraMeth | **0.877 ± 0.0001** | **0.770 ± 0.0001** | **0.782 ± 0.0002** | 0.167 ± 0 |
| Full (52.1×) | Dorado | 0.840 | 0.706 | 0.726 | 0.157 |
| | DeepMod2 | 0.800 | 0.640 | 0.698 | 0.168 |
| | Rockfish | 0.844 | 0.712 | 0.728 | **0.153** |
| | PyraMeth | **0.880** | **0.774** | **0.785** | 0.167 |

**Table S9.** Read-level 5mC detection performance on HG002 (genome-wide, R10.4.1 5 kHz). AUPR: area under precision-recall curve. The corresponding cross-sample and cross-pore breakdown is shown in Figure S3.

| Method | Params | Acc. | AUC | AUPR | FDR |
|---|---|---|---|---|---|
| Dorado | 2.06 M | 0.970 | 0.9822 | 0.9850 | 0.028 |
| DeepMod2 | 1.23 M | 0.965 | 0.9922 | 0.9938 | 0.034 |
| Rockfish | 34.80 M | 0.989 | 0.9979 | 0.9983 | 0.008 |
| PyraMeth | **1.48** M | 0.984 | 0.9964 | 0.9972 | 0.011 |

**Table S10.** Depth-resolved ablation of the site-level estimation module. Site-level Pearson correlation ($r$) with (w/) and without (w/o) learned estimation at 5×, 10×, and full sequencing depth for the four R10.4.1 5 kHz GIAB samples. Δ: absolute improvement from the estimation module. The 5× and 10× columns are reproduced as Table 1 of the main text. The gain is largest in the low-coverage regime and diminishes to near zero at full depth, where simple averaging of read-level calls already saturates.

| | 5× | | | 10× | | | Full depth | | |
|---|---|---|---|---|---|---|---|---|---|
| Sample | w/o | w/ | Δ | w/o | w/ | Δ | w/o | w/ | Δ |
| HG001 | 0.906 | 0.920 | 0.014 | 0.913 | 0.932 | 0.019 | 0.949 | 0.949 | <0.001 |
| HG002 | 0.921 | 0.937 | 0.016 | 0.928 | 0.950 | 0.022 | 0.968 | 0.970 | 0.002 |
| HG003 | 0.899 | 0.917 | 0.018 | 0.908 | 0.931 | 0.023 | 0.950 | 0.954 | 0.004 |
| HG004 | 0.888 | 0.910 | 0.022 | 0.898 | 0.923 | 0.025 | 0.934 | 0.942 | 0.008 |

**Table S11.** Site-level Pearson correlation ($r$) by genomic region with and without the site-level estimation module (HG002, R10.4.1 5 kHz, full depth 84.4×). Δ: absolute improvement from the estimation module. The companion visualization (estimation gain per genomic region) is shown in the main text.

| Region | w/o | w/ | Δ |
|---|---|---|---|
| *Genome-wide* | | | |
| Genome-wide | 0.9639 | 0.9698 | 0.0059 |
| Singletons | 0.9597 | 0.9662 | 0.0065 |
| Non-singletons | 0.9709 | 0.9761 | 0.0052 |
| *Genic* | | | |
| Genes | 0.9744 | 0.9789 | 0.0045 |
| Exons | 0.9847 | 0.9872 | 0.0025 |
| Introns | 0.9707 | 0.9758 | 0.0051 |
| Intergenic | 0.9545 | 0.9618 | 0.0073 |
| Promoters | 0.9841 | 0.9862 | 0.0021 |
| *CpG island* | | | |
| CpG islands | 0.9807 | 0.9834 | 0.0027 |
| CpG shores | 0.9788 | 0.9816 | 0.0028 |
| CpG shelves | 0.9620 | 0.9681 | 0.0061 |
| *Repeat elements* | | | |
| LINE | 0.9688 | 0.9740 | 0.0052 |
| SINE | 0.9540 | 0.9627 | 0.0087 |
| LTR | 0.9621 | 0.9678 | 0.0057 |
| Simple repeats | 0.9424 | 0.9521 | 0.0097 |
| Others | 0.9058 | 0.9187 | 0.0129 |

**Table S12.** Site-level 5mC methylation frequency estimation on an independent HG002 dataset from a portable MinION flowcell (R10.4.1 5 kHz; genome-wide mean coverage 2.9×), benchmarked genome-wide against ONT Open Data HG002 WGBS at CpG sites with $\geq 5\times$ coverage ($n = 9.2 \times 10^5$). The PyraMeth model was trained on benchtop PromethION HG002 reads and applied without retraining. Bold: best value per column.

| Method | Pearson $r$ | Spearman $\rho$ | RMSE |
|---|---|---|---|
| Dorado | 0.871 | 0.761 | 0.175 |
| DeepMod2 | 0.844 | 0.772 | 0.200 |
| Rockfish | 0.893 | 0.771 | 0.165 |
| PyraMeth | **0.911** | **0.813** | **0.143** |

**Table S13.** Computational resource comparison across methylation callers on 40,000 HG002 reads. Elapsed: wall-clock time. CPU: total user CPU time. RSS: peak resident set size. Bold: best value among standalone callers. Dorado performs methylation calling jointly with basecalling, so its reported time reflects the complete basecalling-plus-methylation pipeline and is not directly comparable to the standalone callers (Rockfish, DeepMod2, and PyraMeth), which were timed on pre-basecalled BAM files.

| Method | Params | Elapsed (m:ss) | CPU (s) | RSS (GB) |
|---|---|---|---|---|
| Dorado* | 2.06 M | 23:39 | 7835 | 32.3 |
| DeepMod2 | **1.23** M | 8:39 | 3070 | 19.4 |
| Rockfish | 34.80 M | 7:47 | **1452** | **3.2** |
| PyraMeth | 1.48 M | **5:28** | 1913 | 4.7 |

**Table S14.** Inference benchmarks for PyraMeth on 40 000 HG002 R10.4.1 5 kHz reads across two deployment configurations. The GPU experiment used 4× RTX 3080 Ti; the CPU experiment used an Intel Xeon server without GPU acceleration. GNU `time` was used to record all metrics. RSS: peak resident set size.

| **Metric** | **GPU** | **CPU** |
|---|---|---|
| Elapsed wall-clock time | 5 m 28 s | 2 h 29 m 54 s |
| User CPU time | 1 913 s | 581 204 s |
| System CPU time | 380 s | 198 165 s |
| Percent CPU (approx. cores) | 697% (≈7) | 8665% (≈87) |
| Peak RSS | 4.7 GB | 9.6 GB |

GPU acceleration is the recommended configuration for routine use, completing inference in minutes. The CPU configuration removes the dependency on dedicated graphics hardware and remains a practical option when no GPU is available, with a substantially longer wall-clock time.

**Table S15.** Performance-matched end-to-end pipeline comparison on HG004 chromosome 1. Each comparator is run at its empirically determined minimum sequencing depth at which all three site-level metrics reach parity with PyraMeth at 5×; performance values are therefore approximately equal by design. Depth: actual mean per-chromosome coverage after subsampling, verified by `samtools coverage`[5]. Basecall: wall-clock time for Dorado basecalling without the methylation model, pipelined with read alignment. Methyl: wall-clock time for standalone methylation detection. Total: basecalling + alignment + methylation detection. For Dorado, basecalling and methylation detection are performed in a single integrated pass; Basecall and Methyl are not reported separately, and Total encompasses the complete pipeline. Bold: fastest time per column. All times are reported as h:mm:ss. The companion figure is shown in the main text.

| Method | Depth | Pearson $r$ | Spearman $\rho$ | RMSE | Basecall | Methyl | Total |
|---|---|---|---|---|---|---|---|
| Dorado | 20.1× | 0.9142 | 0.8538 | 0.1478 | n/a | n/a | 2:42:12 |
| Rockfish | 18.1× | 0.9107 | 0.8476 | 0.1551 | 2:17:47 | 37:59 | 2:55:46 |
| DeepMod2 | 39.2× | 0.9103 | 0.8582 | 0.1509 | 4:38:01 | 45:14 | 5:23:15 |
| PyraMeth | 5.0× | 0.9122 | 0.8575 | 0.1408 | **40:34** | **13:46** | **54:20** |

**Table S16.** Full edge-hardware inference benchmark for PyraMeth across all tested batch configurations, on the 40,000-read HG002 workload of Table S14. Throughput and latency are per input read; energy is gross GPU board energy (`nvidia-smi`, 1 Hz, no idle subtraction) per input read and per output modification call (4,214,062 calls). The server ran four GPUs in data parallel; its power is the aggregate board draw of all four.

| Config | Through. | Latency | Avg pwr | Peak pwr | Energy | Energy |
|---|---:|---:|---:|---:|---:|---:|
| | ($\mathrm{rd\,s^{-1}}$) | ($\mathrm{ms\,rd^{-1}}$) | (W) | (W) | ($\mathrm{J\,rd^{-1}}$) | ($\mathrm{J\,call^{-1}}$) |
| *RTX 3080 Ti server (4-GPU, data-parallel)* | | | | | | |
| GPU, b700 | 124.7 | 8.0 | 916 | 1351 | 7.35 | 0.0698 |
| GPU, b128 | 121.7 | 8.2 | 1023 | 1364 | 8.41 | 0.0798 |
| *RTX 4060 laptop* | | | | | | |
| GPU, b256 | 4.1 | 243.5 | 24.1 | 25.9 | 5.86 | 0.0556 |
| GPU, b64 | 4.0 | 249.8 | 22.8 | 26.0 | 5.69 | 0.0540 |
| CPU | 0.3 | 3991.8 | 15.1 | 18.6 | 60.15 | 0.5709 |
| *RTX 1650 laptop* | | | | | | |
| GPU, b64 | 2.5 | 403.7 | 48.2 | 53.4 | 19.44 | 0.1845 |
| GPU, b256 | 2.4 | 423.2 | 46.8 | 55.7 | 19.80 | 0.1879 |

**Table S17.** Hyperparameters for Phase 1 (HTE read-level training) and Phase 2 (site-level estimation) training.

| Phase | Hyperparameter | Value |
|---|---|---|
| Phase 1 | Optimizer | Adam |
| | Learning rate | $10^{-3}$ |
| | $\beta_1, \beta_2$ | 0.9, 0.999 |
| | LR scheduler | ReduceLROnPlateau (factor 0.1, patience 0) |
| | Batch size | 512 |
| | Training samples | ≈30 M read–site pairs at 10× coverage |
| | Validation set | 1% random hold-out of HG002 training data |
| | Early stopping | Validation loss |
| | Model dimension $D$ | 128 |
| | Embedding dim $d_e$ | 4 |
| | Attention heads | 1 (single-head) |
| | FF expansion | 4 |
| | DropPath $p$ | 0.2 |
| | Dropout $p$ | 0.2 |
| Phase 2 | Loss | Mean squared error (MSE) |
| | Batch size | 2400 (sites) |
| | BiGRU hidden $H$ | 32 |
| | Input positions $L_s$ | 11 |
| | Signal histogram bins | 20 |
| | Validation set | HG002 chromosome 3 at ≈ 10× coverage |
| | Early stopping | Validation MSE |

### Supporting Methods

#### Read subsampling for coverage depth experiments

To assess performance across sequencing depths, nanopore reads were randomly subsampled to target depths of 5×, 10×, 20×, 30×, 40×, 50×, 60×, and 70× using `rasusa` v2.0.0[6]. Five independent subsamplings were performed at each depth; all reported metrics are means over the five replicates. For the performance-matched end-to-end pipeline comparison, reads for each comparator were subsampled to the empirically determined performance-matched depth using `samtools view` v1.18, and actual mean depths were verified with `samtools coverage`.

#### Genome annotation tracks

Genomic annotation tracks for the CHM13 v2.0 reference (T2T-CHM13v2.0/ hs1 assembly) were downloaded from the UCSC Genome Browser[7] (`https://genome.ucsc.edu`). CpG island, shore, and shelf annotations were obtained from the CpG Islands track; gene body and promoter annotations from the RefSeq Genes track; and repeat element classifications (LINE, SINE, LTR, simple repeats, and other) from the RepeatMasker track. Promoters were defined as the 2 kb window upstream of each annotated transcription start site.

#### Regulatory-element methylation-frequency evaluation

Accessible chromatin was defined using the conservative IDR-thresholded ATAC-seq peaks from three biological replicates of the GM12878 lymphoblastoid cell line, which is derived from NA12878/HG001[8] (ENCODE experiment ENCSR637XSC, file ENCFF654BVB; `https://www.encodeproject.org/experiments/ENCSR637XSC/`). The peak coordinates were converted from GRCh38 to T2T-CHM13v2.0/hs1 using the UCSC `hg38ToHs1` chain; 19,033 uniquely mapped chromosome 1 peaks were retained. Proximal and distal enhancer-like signatures (pELS and dELS) were obtained from the GM12878 ENCODE cCRE annotation (experiment ENCSR820WFY, file ENCFF590IMH) and converted with the same chain. For the 10× read-subsampling condition, EM-seq and the four caller outputs were first restricted to the identical shared CpG set and then intersected separately with ATAC, pELS, and dELS intervals. To avoid domination by the near-binary methylation mass, each analysis was restricted to reference EM-seq frequencies of 0.1–0.9, leaving 24,625 ATAC-overlapping CpGs, 1,747 pELS-overlapping CpGs, and 2,112 dELS-overlapping CpGs. For prediction $\hat{y}_i$ and EM-seq reference $y_i$, MAE was $n^{-1}\sum_i |\hat{y}_i - y_i|$, RMSE was $\sqrt{n^{-1}\sum_i (\hat{y}_i - y_i)^2}$, Median AE was $\mathrm{median}_i\,|\hat{y}_i - y_i|$, and tolerance accuracy was the fraction satisfying $|\hat{y}_i - y_i| \leq 0.20$.

#### UMR and DMV recovery evaluation

Regional recovery was evaluated on chromosome 1 of one HG001 $5\times$ read-subsampling replicate. EM-seq and the four nanopore caller outputs were first harmonized to the same 2,190,653 CpG sites while retaining each caller's observed CpG coverage as the MethyLasso weight. MethyLasso v1.0[9] was then run with identical settings for every input and a minimum CpG coverage of one. EM-seq calls defined the reference regions. For region-level metrics, predicted and reference regions were matched one-to-one by maximum-cardinality matching after requiring at least 50% reciprocal overlap. Base-pair precision, recall, F1, and Jaccard were calculated from the genomic unions of the predicted and reference intervals. The DMV analysis used MethyLasso's UMR-DMV output category, which denotes merged low-methylation valleys containing a DMV.

#### Promoter methylation-state and cCRE-PLS activity recovery

The promoter analysis used the HG001 $10\times$ read-subsampling condition described above and the same CpG sites shared by EM-seq, DeepMod2, Dorado, PyraMeth, and Rockfish. Strand-aware RefSeq[10] promoter intervals extended 2 kb upstream and 200 bp downstream of each transcription start site. GM12878 cCRE annotations (ENCODE experiment ENCSR820WFY, file ENCFF590IMH) were converted from GRCh38 to the hs1 assembly (T2T-CHM13v2.0) with the UCSC `hg38ToHs1` chain; promoters overlapping a promoter-like signature (PLS) interval defined the functional subset. Promoter methylation was the unweighted mean of site-level frequencies, and the primary analysis required at least five common CpGs per promoter. The primary set contained 5,425 eligible promoters, including 1,296 PLS promoters. Promoter methylation states were defined as low ($< 0.2$), intermediate (0.2–0.6), or high ($> 0.6$) relative to EM-seq. Accuracy was the fraction assigned to the same state as EM-seq; macro-precision and macro-F1 were the unweighted means across the three states. For the activity analysis, methylation below 0.2 was treated as the predicted positive class and overlap with a cCRE-PLS interval as the reference label; recall and F1 were calculated across all eligible promoters. These promoter-level comparisons are descriptive and were not used to claim superiority in continuous promoter methylation error.
